# Double-edged DNA structure code in genome evolution

**DOI:** 10.64898/2026.12.11.773098

**Authors:** Likang Niu, Nina Allen, Haopeng Yu, Zoë A.E. Waller, Yiliang Ding, Huakun Zhang

## Abstract

Non-canonical DNA structures can both regulate transcription and threaten genome integrity, yet whether this conflict has measurably shaped genomes remains unknown. Here we analyse 48,927 genomes for putative i-Motifs (iMs), cytosine-rich intercalated non-canonical DNA structures. Genomically, these sequences are enriched in eukaryotes relative to composition-matched null models but depleted in bacteria and archaea, with enrichment intensifying at transitions to eukaryogenesis and vertebrate complexity, and peaking in mammals. Locus-wise, aligning iMs across the 241-mammal dataset reveals the youngest, primate-specific iMs fold most stably, whereas the oldest, most conserved iMs fold least stably, suggesting long-term purifying selection has preferentially removed the most stable variants. Across the great apes, iM landscapes remain largely conserved, yet humans exhibit a stronger association between promoter iMs and gene expression and have acquired a strand-specific bimodal distribution around transcription start sites. Strikingly, human-specific iMs, evolutionarily young and not yet subject to purifying selection, are enriched in type 2 diabetes and insulin-resistance genes and coordinately upregulated in the ageing gut, indicating recent regulatory innovations may impose latent disease costs. Adaptive innovation and disease liability are thus two faces of a single structural coin, a cost selection has pruned in ancient iMs but not yet in the youngest.

**Key Points:**

1. iMs are enriched in eukaryotes but depleted in prokaryotes, scaling with complexity to peak in mammals.
2. Ancient conserved iMs fold weakly while young primate-specific iMs fold most stably.
3. Human-specific iMs concentrate near type 2 diabetes/insulin genes, exposing the regulation–disease duality of non-B DNA.

**Graphical abstract:** 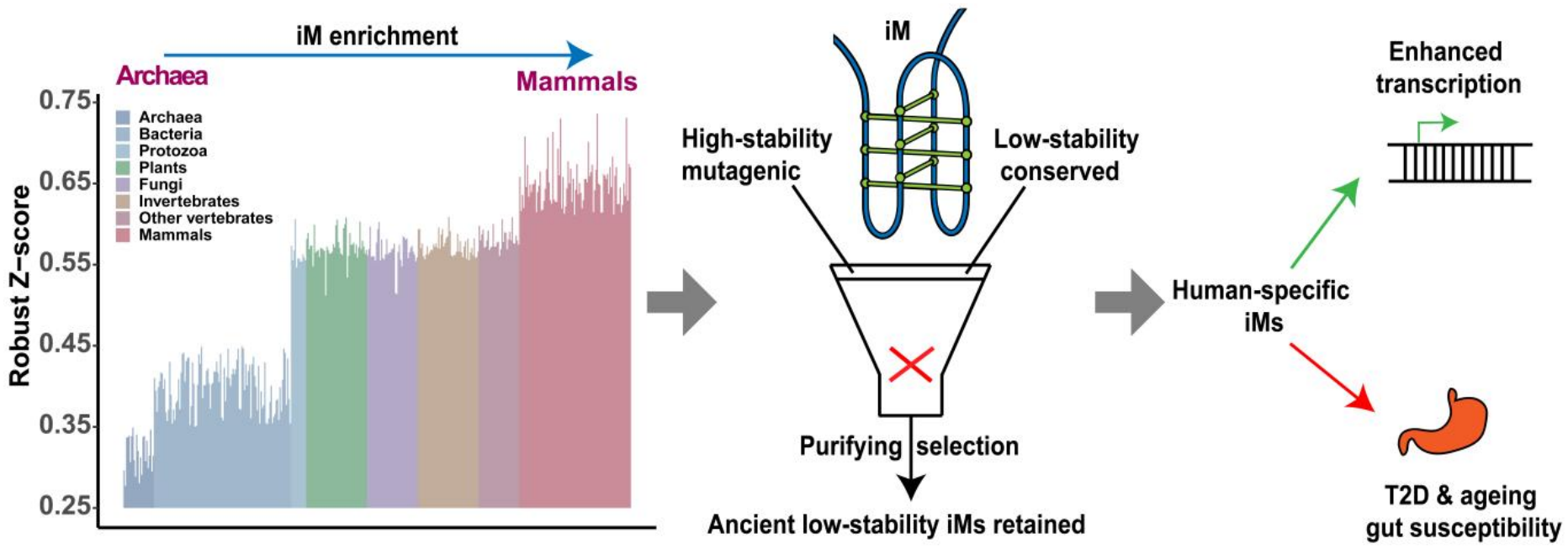

## Introduction

Natural selection acts not only on DNA sequence but also on the structural conformations DNA can form[1–3]. Beyond the canonical B-form double helix[4], DNA folds into a range of non-B structures that actively participate in DNA replication, telomere maintenance, genome stability and transcriptional regulation[5–7]. On the one hand, accumulating evidence suggests that these non-B DNA structures are not accidental by-products of sequence composition but functional elements shaped by selection: their genomic positions are conserved across species, they are enriched at regulatory regions such as promoters, and their density correlates with biological complexity[8–10]. On the other hand, the biophysical properties that confer regulatory function, the capacity to adopt stable, non-duplex conformations, can also obstruct replication fork progression, stall DNA polymerases, trigger error-prone repair pathways, and induce deletions, insertions, and chromosomal rearrangements[11,12]. Non-B DNA structures thus present a paradox: they appear to be simultaneously maintained by selection for their regulatory roles and selected against for their mutagenic potential. This tension has been conceptualised as a “blessing and curse” inherent to non-B DNA, and it carries a powerful but largely untested evolutionary prediction that the same structural elements that drive adaptive innovation may also increase disease susceptibility[13].

i-Motifs (iMs) are one of the prominent DNA non-B structures formed by cytosine-rich sequences through intercalated, hemi-protonated C·C^+^ base pairing[14,15]. Because this base pairing requires cytosine protonation, iMs were long considered stable only under acidic conditions[14]. This scepticism began to erode by systematic sequence studies demonstrating that C-tracts can fold into stable iM conformations at room temperature and physiological pH[16]. The decisive evidence came from two complementary approaches: the development of iMab[17], an iM-specific antibody that directly visualised these structures in living human cell nuclei, and genome-wide CUT&Tag mapping, which identified more than 50,000 iM regions across multiple human cell lines and revealed their striking enrichment at gene promoters and active chromatin marks, including H3K4me3 and H3K27ac[18]. However, subsequent studies have demonstrated that iMab can also recognise unfolded C-rich single-stranded DNA containing short tracts of two to three consecutive cytosines, highlighting the need for careful interpretation of antibody-based detection when inferring iM formation *in vivo*[19]. Notably, although approximately 71.6% of these iM regions overlap with G-quadruplex (G4) sites on the complementary strand, iMs recruit distinct protein partners, principally members of the hnRNP family, and can exert regulatory effects independent of, and sometimes opposing, those of G4s at the same locus[20]. This pH-dependence positions iMs as uniquely suited to sense and respond to microenvironmental acidity—a regulatory dimension not accessible to G4s alone. Moreover, recent work has demonstrated that while both G4 and iM formation are required for insulin promoter activation, expression levels correlate with iM, but not G4, stability[21], indicating that iM folding strength can modulate transcriptional output independently of G4 stability. These features make iMs a compelling candidate for testing the regulatory–mutagenic duality of non-B DNA.

Functionally, iMs have been confirmed to participate in the regulation of various key biological processes[21,22]. Studies show that iM binding to hnRNP LL in the *BCL2* promoter activates transcription[23], while small molecule ligands IMC-48 and IMC-76 can modulate gene expression by regulating the dynamic equilibrium between iM and hairpin structures[24]. In *c-MYC*, iM formation exhibits transcriptional repression[25]. Yet the same structural stability that enables regulation also carries a cost: iM formation also affects DNA replication, telomere maintenance, and genome stability[26]. For example, in human cells, the iM formation capacity of d(TCCC)ₙ repeats positively correlates with genomic deletion frequency, when *n* ≥ 9, stable formation at neutral pH leads to 5’ deletions in 100% of cloned samples, suggesting iMs can directly cause genomic instability as replication obstacles[27]. In telomeric regions, iM formation inhibits telomerase activity, leading to telomere unwrapping and activation of the DNA damage response[28,29]. Beyond animals, recent work has also identified RNA iMs in plants, where they are enriched in 5′ untranslated regions and modulate translation, suggesting that iM-mediated regulation may operate across diverse eukaryotic lineages[30]. These observations hint that iMs may embody the regulatory–mutagenic duality characteristic of non-B DNA.

Here, we use putative iMs as a model to ask whether the regulatory–mutagenic duality of non-B DNA has shaped genome evolution, integrating 48,927 genomes spanning the tree of life to map where selection has acted on iM-forming sequences. Against composition-matched null models, iM abundance departs from neutral expectation in opposite directions across the prokaryote–eukaryote divide: it is depleted in prokaryotes and enriched in eukaryotes, and it increases with biological complexity, peaking in mammals. Within mammals, iMs resolve into a functional spectrum characterised by an unexpected evolutionary gradient: folding stability is lowest among ancient, deeply conserved elements involved in developmental regulation and highest among recently evolved, primate-specific elements associated with sensory innovation. Across the great apes, this landscape is remarkably conserved at the chromosome level, yet the human lineage alone has acquired a distinct regulatory architecture, including a strand-specific bimodal arrangement of iMs at transcription start sites and a tighter coupling between putative promoter iMs and gene expression. Critically, the human-specific putative iMs underlying these regulatory features are enriched in type 2 diabetes and insulin-resistance genes, providing genome-wide evidence that the regulatory gains that distinguish human biology may confer an intrinsic susceptibility to metabolic disease.

## Materials and methods

### Data collection and species selection

Genomic data were systematically collected from the RefSeq database for 48,927 genomes covering major branches of the tree of life, including archaea, bacteria (hereafter collectively referred to as prokaryotes), protozoa, fungi, plants, invertebrates and vertebrates[31]. Among mammals, we focused on six great ape species: human (*Homo sapiens*), chimpanzee (*Pan troglodytes*), bonobo (*Pan paniscus*), gorilla (*Gorilla gorilla*), Bornean orangutan (*Pongo pygmaeus*) and Sumatran orangutan (*Pongo abelii*), using their latest chromosome level genome assemblies[32] (Supplementary Table S1). Gene annotation files were downloaded for all species.

### iM prediction

Putative iM sequences were identified using iM-Seeker, a machine learning tool that uses a balanced random forest classifier for folding status and an extreme gradient boosting regressor for folding strength (accuracy 81%)[33,34]. Parameters were: C tract length ≥3 bp, loop length 1–12 bp, non-overlapping sliding scan. iM density was normalised to the number per megabase (Mb) (Supplementary Table S2).

### Random model and selection analysis

To model neutral expectations, we generated 10 Mb random sequences across nine GC content gradients (10–90%, 10% intervals), with 30 replicates per GC level, and calculated iM density using iM-Seeker. A smoothing spline was fitted to establish the background relationship between GC content and iM density.

For each real genome, the residual between observed and predicted iM density was calculated (Δᵢ = observed densityᵢ − predicted densityᵢ). A robust *Z*-score was then computed: *Z*ᵢ = (Δᵢ − median(Δ)) / (1.4826 × MAD(Δ)), where MAD(Δ) = median(|Δ − median(Δ)|). |*Z*| > 1.96 (two-sided 95 % confidence) was considered significant enrichment (*Z* > 1.96) or depletion (*Z* < −1.96); |*Z*| ≤ 1.96 was considered neutral.

To account for multiple testing across 48,927 genomes, we applied the Benjamini-Hochberg false discovery rate (FDR) correction to the *P* values derived from robust *Z*-scores. Genomes with FDR < 0.05 were considered significantly enriched or depleted after correction.

### Partial correlation analysis

To test whether the correlation between iM enrichment (robust *Z*-score) and biological complexity could be explained by passive genomic features rather than selection, we performed Spearman partial correlation analyses adjusting for two genomic covariates: log₁₀-transformed genome size and gene density (genes per Mb). GC content was not included as a covariate because it is intrinsically controlled by the composition-matched null model used to generate the *Z*-scores. Partial correlation coefficients and their significance were computed using the R package ppcor. The analysis was conducted on 48,927 genomes with complete data for all variables.

### Taxonomic and macro evolutionary analysis

Taxonomic lineage information was obtained from the NCBI Taxonomy database[35]. A taxonomic proxy tree was constructed from NCBI taxonomy records. iM density and robust *Z*-scores were mapped to terminal nodes as two independent traits, with *Z*-scores normalised to 0–1 scale. Visualisations were generated using tvBOT[36]: iM density as an inner heatmap, normalised *Z*-scores as outer bar plots.

### Mammalian conservation analysis

The Zoonomia 241 mammal alignment (HAL format) was downloaded from UCSC[37]. Human putative iM coordinates (T2T CHM13) were lifted to hg38 using liftOver (-minMatch=0.95)[38] and then mapped to 240 non-human mammals using halLiftover[39]. For each target species, the base alignment rate was calculated as the percentage of aligned bases relative to the original putative iM length. Putative iMs overlapping the Y chromosome or the X chromosome pseudoautosomal regions (PARs) were excluded.

Two metrics were calculated per iM: N1 (number of species with alignment rate ≥90 %, highly conserved) and N2 (number of species with alignment rate ≤10 %, highly absent or rapidly evolving). iMs were classified using the criteria established for mammalian conserved elements[40], as previously applied to G4s[41]: C1 (N1≥120 and N2≤25), C2 (20≤N1≤50 and N2≤120) or C3 (N1≤50 and N2≥180). The remainder were classified as “Other”.

Validation analyses included: (1) lineage specific alignment rates (primates vs non primates; Wilcoxon rank-sum test); (2) PhastCons conservation scores (bigWigAverageOverBed; Wilcoxon rank-sum test); (3) structural stability scores from iM-Seeker (Wilcoxon rank-sum test); and (4) GREAT GO:BP enrichment (background: all genome wide putative iMs; FDR < 0.05)[42].

### Great ape comparative genomics

Whole genome alignments for six great ape species were generated using the MAP-SEA pipeline[43]. Pairwise orthologous chromosome alignments were performed, with specialised handling for chromosomes 2, 5 and 17 to account for fusion and translocation events. Alignment parameters followed UCSC human chimpanzee settings (human chimp.v2 scoring matrix). iM density per orthologous chromosome pair was calculated and visualised as heatmaps.

Putative iM coordinates were mapped to pairwise alignments using BEDTools[44] and classified as shared or species specific based on coordinate consistency (±3 bp). Shared iMs were integrated into a cross species connection graph, generating a binary presence/absence matrix visualised with UpSetPlot[45]. Putative iMs were grouped as “all-ape shared”, “Homininae shared”, “Hominini shared” or “human-specific”.

### Functional genomics

Promoters were defined as 1 kb upstream of the TSS. Putative iMs were associated with promoters using BEDTools[44]. Fold enrichment (FE) was calculated as the proportion of putative iMs within a group falling in promoters divided by the proportion of promoter length in the genome. KEGG enrichment analysis was performed using ClusterProfiler[46] (FDR < 0.05).

For TSS density analysis, putative iMs were mapped around TSSs with strict strand distinction (template vs. non-template). At each relative position, the number of covering iMs was calculated and expressed as iM density (iMs per Mb). For the main meta-profiles (±1 kb window), Gaussian smoothing was applied to visualise the overall distribution trend. To test the robustness of this pattern, unsmoothed densities were analyzed across multiple windows (±100, ±200, ±500, and ±1 kb).

Gene expression analysis used RNA-seq data from GEO (GSE120271, GSE127898)[47]. All samples correspond to untreated, basal cellular conditions without pharmacological or genetic perturbation. Reads were aligned to the respective reference genomes using HISAT2[48] and quantified using StringTie[49] to obtain TPM values. For expression correlation analysis, TPM values were compared genome-wide between protein-coding genes carrying at least one putative iM within the promoter region and those lacking any.

Age-stratified transcriptomic data across multiple human tissues (spanning 20–70 years of age) were obtained from the voyAGEr database[50]. Genes were selected based on two criteria: (i) carrying one or more putative iMs with an iM score ≥ 0.5 within ±500 bp of the transcription start site, and (ii) annotated to type 2 diabetes or insulin resistance pathways. Expression *Z*-scores for the terminal ileum and transverse colon were extracted for these genes. For visualisation, an age-expression matrix was generated, and genes were hierarchically clustered. *Z*-scores were capped at [−2, 2] to enhance contrast. Heatmaps were generated using a red-blue diverging colour scale and age annotation.

We validated TSS-proximal iM annotations using two independent ATAC-seq overlap analyses via BEDTools[44]: (i) iMab CUT&Tag peaks within ±1 kb of TSS[18] vs ATAC-seq (GSE260781) in HEK293T cells; and (ii) high-confidence predicted iM peaks (score ≥ 0.5) within ±1 kb of TSS vs ATAC-seq (GSE274771) in the T2T assembly.

### Selection analysis on iM substructures

We compared evolutionary constraints between stems (C-tracts) and loops within promoter-proximal iMs across three primate-defined groups (all ape shared, hominid shared, hominin shared). Each iM was partitioned into stems and loops based on the motif structure identified by iM-Seeker. We performed HKA tests[51,52] comparing stems vs loops, stems vs 4-fold degenerate sites (4FD), and loops vs 4FD, with 4FD serving as a neutral reference. Within this framework, the within-species polymorphism (P) and between-species divergence (D) counts of each region were organised into 2×2 contingency tables and tested with Fisher’s exact test, reporting the resulting odds ratio (OR) as the effect size with 95% confidence intervals. Additionally, we used PhyloFit[53] from the PHAST package to estimate relative substitution rates for stems and loops independently under a REV substitution model, using the known primate phylogeny.

### Circular dichroism spectroscopy

Circular dichroism (CD) spectroscopy was performed on ten representative iM-forming sequences: two from each of the four great ape groups (hominid, homininae, hominini, human-specific) and two from promoter regions of type 2 diabetes/insulin resistance genes. The CD spectra of the sequences were recorded on a JASCO 1500 spectropolarimeter under a constant flow of nitrogen at 20 °C. The samples were pre-annealed (5 min at 95 °C followed by cooling overnight to RT) at 10 μM in 10 mM sodium cacodylate and 100 mM KCl buffer at pH 5.50 or pH 7.00. Six spectra scans were accumulated from 200 nm to 400 nm with a data pitch at 0.5 nm, scanning speed of 200 nm/min with 1 second response time, 1 nm bandwidth, and 200 mdeg sensitivity. Data were baseline-corrected for each buffer and zero-corrected at 320 nm.

### UV melting

UV melting experiments were carried out using a Jasco V-750 UV–Vis spectrophotometer. C-rich sequences were prepared at 2.5 μM in 10 mM NaCaco buffer with 100 mM KCl at pH 5.5. Samples were initially held at 4 °C for 10 minutes, followed by a gradual temperature ramp from 4 °C to 95 °C at 1 °C/min, with absorbance recorded at 260 nm and 295 nm in 1 °C intervals, following a 300 s hold at each temperature. Raw data fitted in Origin with non-linear curve fit (Boltzmann, Levenberg Marquardt iteration algorithm) and the average T_m_ and standard error calculated for 3 independent repeats. Statistical significance between each set determined by two sample T-test with Welch correction (\**P* < 0.05, \*\**P* < 0.01, \*\*\**P* < 0.001; ns, not significant).

### Ancestral state reconstruction

From the full dataset, a balanced representative sample of 400 species was selected. A phylogenetic proxy tree was then constructed based on the NCBI taxonomic hierarchy: each taxonomic rank (domain, phylum, class, order, family, genus) was treated as a unit branch length, and all branches were assigned an equal length of 1 to create an ultrametric tree. The tree was rooted using the midpoint method. Robust *Z*-scores were mapped as a continuous trait onto the tree, and ancestral states were reconstructed using maximum likelihood under a Brownian motion model as implemented in the fastAnc function of the phytools R package[54]. Net increases in iM enrichment at key evolutionary transitions were quantified as the difference ( Δ *Z*) between target crown nodes and their respective outgroup reference nodes. The 95% confidence intervals of Δ *Z* were used to assess significance; intervals excluding zero were taken as evidence of independent enrichment beyond phylogenetic inheritance.

### Population genetic analysis

Human-specific putative iM coordinates (hg38) were intersected with the 1000 Genomes Project Phase 3 GRCh38 sites VCF[55] using bcftools[56]. Allele frequencies (AF) were extracted for all overlapping loci, and minor allele frequency (MAF) was calculated as min(AF, 1 − AF). A background set of 100,000 randomly sampled genomic positions was analysed identically. The MAF distributions of human-specific putative iMs and background loci were compared using a two-sample Wilcoxon rank-sum test and visualised with overlaid density histograms in R.

### Statistical analysis

All computational analyses were performed in R (version 4.5.2) and Python (version 3.11.10), with custom scripts used for statistical analysis, sequence processing, and genomic data visualisation.

## Results

### iM density systematically exceeds the neutral expectation in eukaryotes but falls below it in bacteria and archaea

Whether non-canonical DNA structures are by-products of sequence composition or functional elements shaped by selection remains unresolved. For iMs, the question is especially pressing, because iM formation requires only cytosine-rich tracts, and cytosine content itself varies more than two-fold across cellular life[57]. To distinguish selection from composition, we built a null model based on each genome’s intrinsic nucleotide composition. For each genome, we asked whether its iM density deviates from the expectation for a random sequence of identical GC content (Supplementary Fig. S1), thereby distinguishing systematic enrichment or depletion from the passive effects of nucleotide composition alone. We then computed a robust *Z*-score to quantify this deviation for each genome.

Across the full range of GC content, eukaryotic genomes consistently carried more putative iMs than the null model predicted, whereas archaeal and bacterial genomes carried fewer (Fig. 1A,B). Crucially, these represent two opposing departures from the neutral expectation, enrichment in eukaryotes and depletion in prokaryotes, rather than deviations in the same direction, suggesting that the net outcome of selection on putative iMs differs fundamentally between the two domains. Quantifying this with robust *Z*-scores, most prokaryotic genomes fell within or below the neutral range (*Z* ≤ 1.96), while eukaryotic genomes showed strongly positive *Z*-scores (Fig. 1C). This suggests that iMs are being preferentially maintained in eukaryotic genomes and depleted in prokaryotes, paralleling the enrichment–depletion asymmetry previously reported for G4-forming sequences across the same evolutionary divide[58,59].

**Fig. 1.**
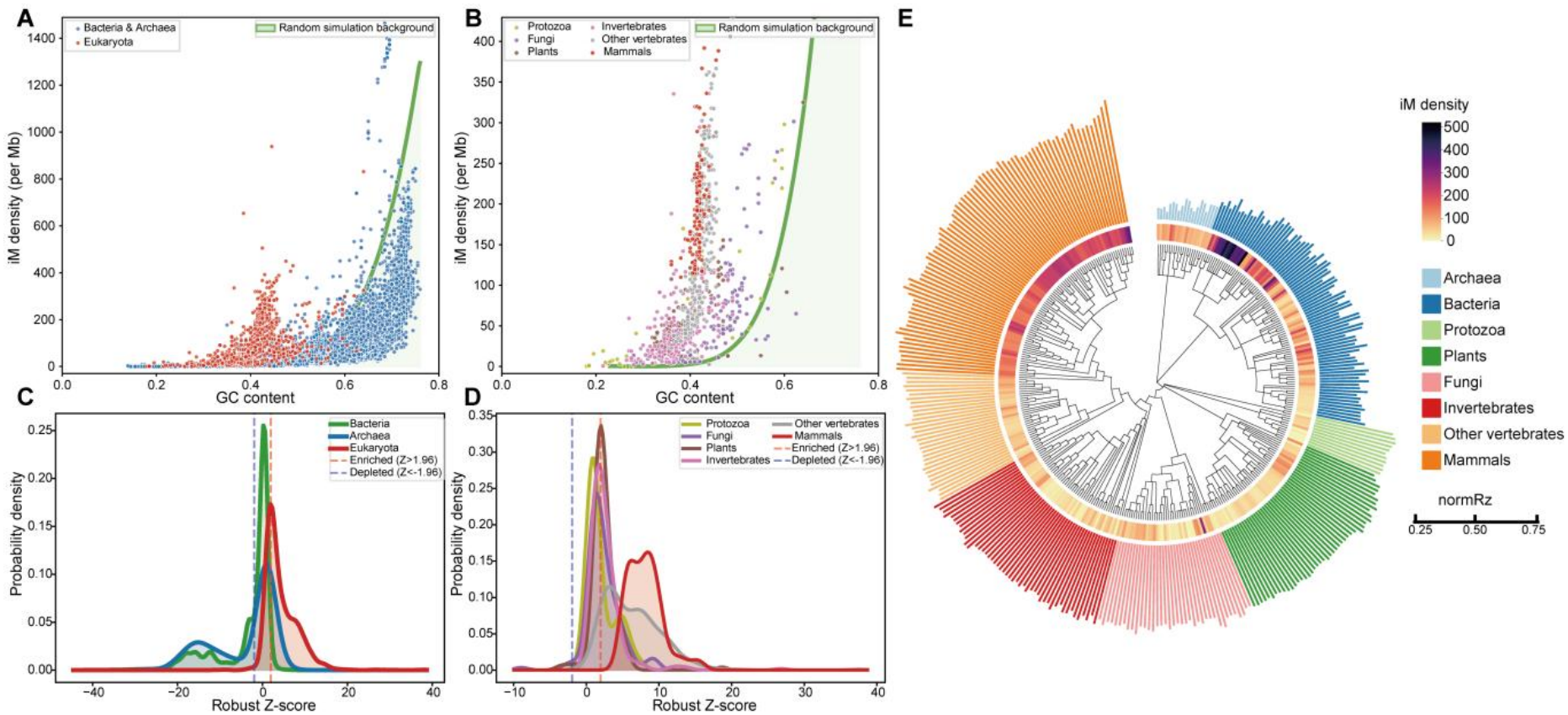
Non-random enrichment and punctuated evolution of putative iMs across the tree of life. (A) Comparison of iM density between real genomes (dots) and randomised simulated background (green curve) across GC content gradients. Bacteria and Archaea vs. Eukaryota. (B) Detailed comparison within major eukaryotic clades (Protozoa, Plants, Fungi, Invertebrates, Other vertebrates, and Mammals). (C) Distribution of robust *Z*-scores, quantifying the genome-wide deviation from the neutral model. Bacteria and Archaea vs. Eukaryota. The dashed line indicates the significance threshold (*Z* = 1.96). (D) Distribution of robust *Z*-scores within major eukaryotic subgroups, showing an increasing trend correlated with biological complexity. (E) A circular taxonomic tree of representative species. The inner heatmap shows iM density (light yellow, low; dark purple, high), and the outer bar plot shows the normalised robust *Z*-score. Longer bars indicate stronger enrichment relative to the composition-matched null model; the progression from short to long bars across the tree corresponds to the increasing enrichment from archaea and bacteria to mammals.

Within eukaryotes, *Z*-scores increase with biological complexity and peaked in mammals; the proportion of genomes classified as significantly enriched increased from a minority in basal eukaryotes to nearly 100% in mammals (Fig. 1D; Supplementary Fig. S2). Mapping iM density and selection intensity onto a species tree, apparent jumps clustered around three nodes: the origin of eukaryotic cells, the emergence of multicellularity and the rise of vertebrate complexity (Fig. 1E). However, ancestral state reconstruction using maximum likelihood on a balanced sample of 400 species confirmed that the transitions to eukaryotes and to vertebrates each entailed a significant net increase in iM enrichment (Δ*Z* = 10.36, 95% CI [6.99, 13.73] and Δ*Z* = 4.43, 95% CI [0.88, 7.99], respectively), whereas the emergence of multicellular animals did not add a significant independent increase beyond the eukaryotic background (Δ*Z* = 2.05, 95% CI [−1.45, 5.55]) (Supplementary Fig. S3). These three transitions also coincide with expansions in genome size, regulatory complexity and non-coding DNA, raising the possibility that iM enrichment in eukaryotes partly reflects an enlarged sequence substrate rather than selection on iM function itself. However, the association remained significant after controlling for genome size and gene density (Supplementary Figs. S4 and S5). This substrate-based explanation applies only to the eukaryotic side of the pattern. The systematic depletion of iMs in prokaryotes, below rather than around the composition-matched null, requires an additional force, most likely purifying selection against iM-forming sequences in organisms lacking the helicase and chromatin systems needed to manage non-B DNA structure[60,61]. If purifying selection removes iMs in one domain, the symmetrical enrichment in the other is unlikely to be entirely passive. The enrichment–depletion asymmetry was robust to multiple-testing correction, with all mammalian genomes classified as enriched remained significant, while the vast majority of prokaryotic genomes remained neutral or depleted after correction (Supplementary Fig. S6).

### Human putative iMs form a conservation gradient from ancient regulators to primate-specific elements

Because iM enrichment was strongest in mammals, we next asked when individual human putative iMs arose during mammalian evolution. Using the Zoonomia 241-mammal reference-free alignment[37,39], we computed base-wise alignment rates for every human putative iM across 240 non-human genomes and classified them into three categories (Fig. 2A–C): highly conserved (C1, 16.2%), evolutionarily dynamic (C2, 20.4%), primate-specific (C3, 32.9%) and others. C1 iMs maintained high coverage in both primates (median = 98.5%) and non-primates (median = 87.4%). C2 iMs were well represented in primates (median = 90.6%) but substantially reduced in non-primates (median = 44.7%). C3 iMs were essentially primate-specific: at least 75% of C3 iMs showed zero coverage in non-primates (median = 0%, Q3 = 0%), while their median coverage in primates was 47.6% (Supplementary Fig. S7). PhastCons scores declined steadily from C1 to C3, as expected (Fig. 2D).

**Fig. 2.**
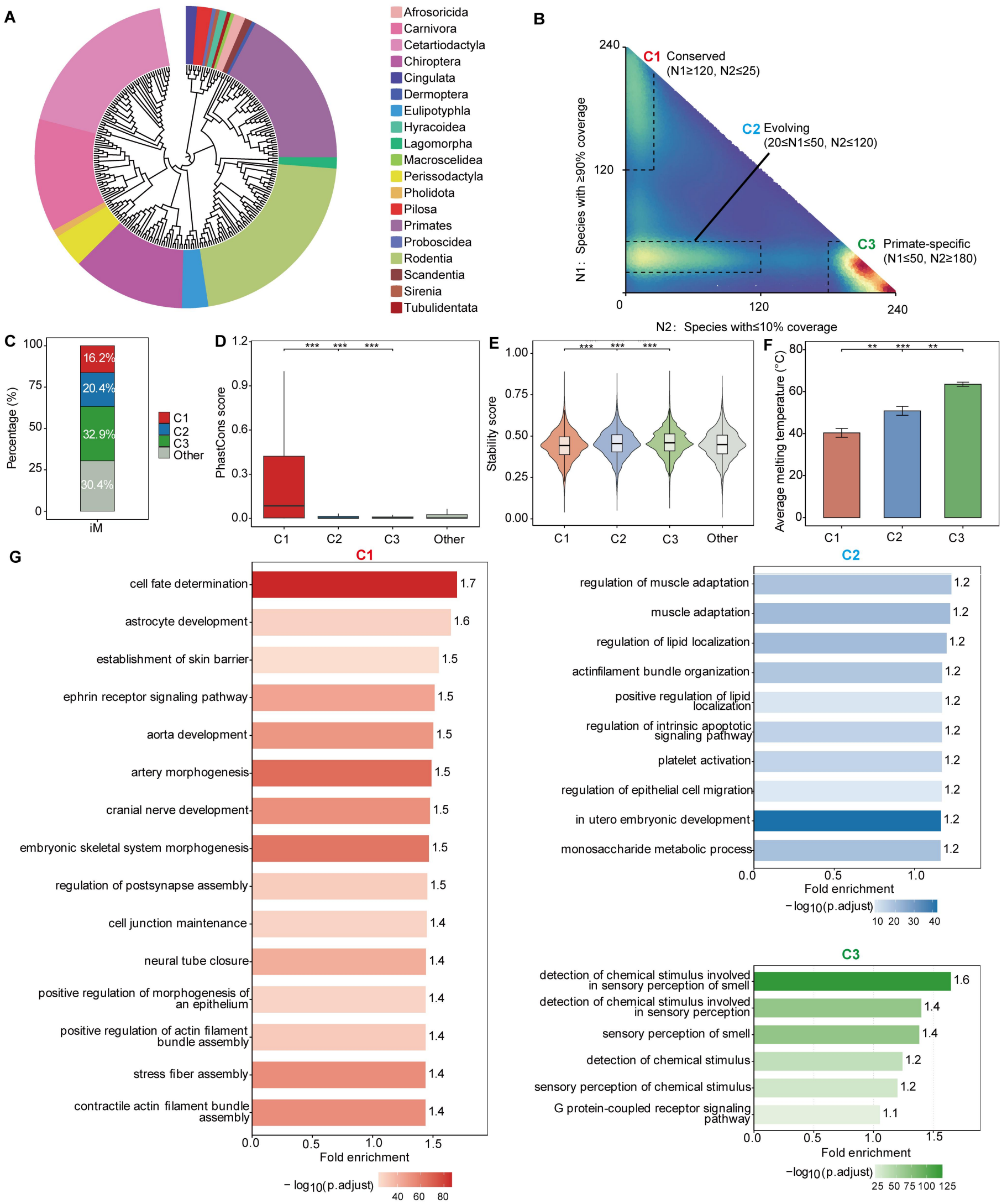
Mammalian evolutionary landscape of putative iMs reveals a conserved gradient from ancient weakly-folding regulators to stable primate-specific elements. (A) Phylogenetic tree of the 241 mammalian species in the Zoonomia alignment. (B) Scatter plot of N1 (number of species with alignment rate ≥90%) versus N2 (number of species with alignment rate ≤10%) for iMs. Three major evolutionary categories (C1, C2, C3) are delineated by dashed lines; elements falling outside these boundaries are classified as “Other”. (C) Proportion of iM regions falling into each evolutionary category.“Other” comprises elements whose alignment patterns do not meet the thresholds for C1, C2, or C3. (D) Box plots comparing PhastCons conservation scores among C1, C2, and C3 iMs. \*\*\**P* < 0.001, two-sided Wilcoxon rank-sum test. (E) Violin plots comparing predicted structural stability scores among C1, C2, and C3 iMs. \*\*\**P* < 0.001, two-sided Wilcoxon rank-sum test. (F) Bar plots showing average melting temperatures of representative C1, C2 and C3 iM sequences measured by UV melting assays at 295 nm. \*\**P* < 0.01, \*\*\**P* < 0.001, two-sided Welch’s t-test. Error bars, SEM (n = 5 sequences). (G) GREAT GO:BP enrichment for genes associated with C1, C2, and C3 iMs. Representative terms are shown.

The structural stability predicted by iM-Seeker showed the opposite gradient: C3 iMs were significantly more stable than C1 or C2 (Fig. 2E). This inverse gradient suggests that long-term purifying selection has preferentially removed the most stable, and potentially most mutagenic, iM variants from the conserved set, retaining those whose folding strength suffices for regulatory function without imposing high costs on genome integrity. An analogous stability–conservation trade-off has been reported for G4 motifs across hundreds of species[62]. C3 iMs, being recent, have not yet undergone this filtering.

To validate this predicted stability hierarchy (C1 < C2 < C3), we examined a set of representative sequences: five from each category C1-C3 (Table S3; Supplementary Figs. S8 and S9). We performed UV melting experiments in buffer containing 10 mM NaCaco, 100 mM KCl, pH 5.5. Measurements monitored at both 260 nm (where nucleic acids generally absorb) and 295 nm (a wavelength specific to iM/G4 formation). At 295 nm, the average melting transition of the C1 set of sequences was 40.3 ± 2.1 °C. The average melting transition of the C2 set was higher (50.8 ± 2.1 °C) and the C3 set was significantly higher still (63.5 ± 1.0 °C) (Fig. 2F). By contrast, the 260 nm data showed a different profile (Supplementary Fig. S10). The C1 average melting transition (46.2 ± 1.6 °C) was higher than that at 295 nm. Moreover, it is clear from the melting data that some of the C1 sequences showed complex melting behaviour, suggesting the coexistence of multiple conformational species. This further indicates that these sequences are not only the least stable but also structurally heterogeneous. Functional enrichment analysis by Genomic Regions Enrichment of Annotations Tool (GREAT) was consistent with a conservation–function gradient[42]. C1 iMs were enriched in fundamental developmental processes (1,019 GO terms), C2 iMs were additionally enriched in signal transduction and broader regulatory categories (697 terms), and C3 iMs were almost exclusively in G protein-coupled receptor (GPCR) signalling and olfactory perception (Fig. 2G). This pattern matches the rapid turnover of olfactory receptor gene clusters in primates[63,64], and echoes the Zoonomia finding that primate-specific cis-regulatory elements concentrate near genes involved in environmental interaction, including odour perception[40], a pattern similarly observed for primate-specific G4s[41]. By contrast, the unclassified putative iMs (∼30.4%) showed low fold enrichments (∼1.1), indicating that they lack strong selective constraints and are not concentrated around specific functional gene classes (Supplementary Fig. S11).

### Putative iM landscapes are highly conserved at the chromosome level across great apes

We next assessed whether the iM enrichment pattern observed at the genome-wide level is preserved at finer chromosomal resolution across six great ape species (*Homo sapiens*, *Pan troglodytes*, *Pan paniscus*, *Gorilla gorilla*, *Pongo pygmaeus*, *Pongo abelii*). Establishing precise orthologous chromosome relationships, accounting for lineage-specific rearrangements such as the human chromosome 2 fusion (Supplementary Fig. S12), we systematically compared putative iM counts and densities.

Total iM numbers ranged from ∼790,000 to ∼980,000 per species. Outside gorilla, densities fell within a narrow band (124.4–127.9 per Mb; coefficient of variation < 1.5%; Fig. 3A,B), indicating that the gross iM landscape has been stable since the great ape radiation. At the individual chromosome level, iM density was highly correlated between orthologous chromosomes (Fig. 3C): chromosomes with high density in humans (e.g. chr11, chr16, chr20) maintained high density in other apes, and low-density chromosomes (e.g. chr4, chr13, chrY) remained consistently low. A similar chromosome-level conservation of pG4 density has recently been reported in T2T great ape assemblies[43], where most of the inter-chromosomal variance was explained by GC content (*R*² ≈ 0.96). A few lineage-specific exceptions stood out, most notably human chromosome 22, whose iM density (254.3 per Mb) far exceeded that in other apes (∼101–127 per Mb). Chr22 is acrocentric and enriched in segmental duplications and rDNA-adjacent repeats[65], features that could generate or retain C-rich tracts independently of selection on iM function.

**Fig. 3.**
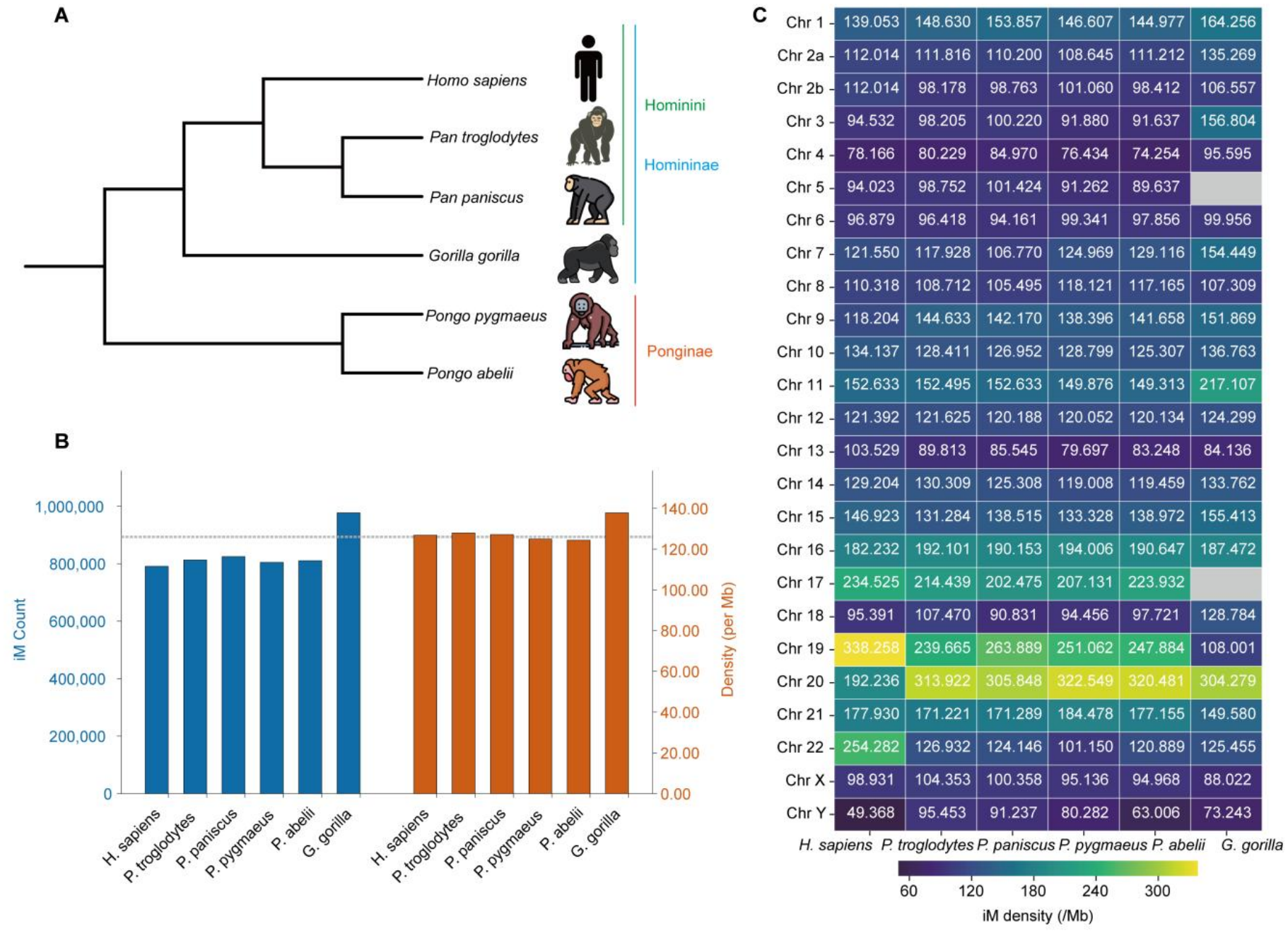
Conserved putative iM landscapes across great ape genomes. (A) Phylogenetic tree showing the evolutionary relationships among six great ape species. Animal icons from Flaticon (https://www.flaticon.com) (B) Global counts and densities per Mb of iM sequences for each species. (C) Heatmap of iM sequence density for each homologous chromosome across species. Rows represent chromosomes (human numbering), columns represent species. Colour intensity indicates density.

### Shared and species-specific putative iMs differ in genomic distribution and functional association

Classifying putative iMs by their presence across the six species (Fig. 4A; Supplementary Fig. S13), we identified ∼315,000 all-ape shared putative iMs (∼32–40% of each species’ total) and 104,000 human-specific putative iMs (present only in the human genome, 13% of the human total). Each species also possessed substantial numbers of lineage-specific putative iMs, with gorilla having the most (319,000; 33%) and bonobo the fewest (76,000; 9%). Part of this disparity probably reflects assembly completeness: the recent T2T great ape assemblies uncovered 5–21% more pG4s than previous assemblies[43], and a comparable effect is expected for iMs. This caveat notwithstanding, the enrichment patterns across groups were internally consistent.

**Fig. 4.**
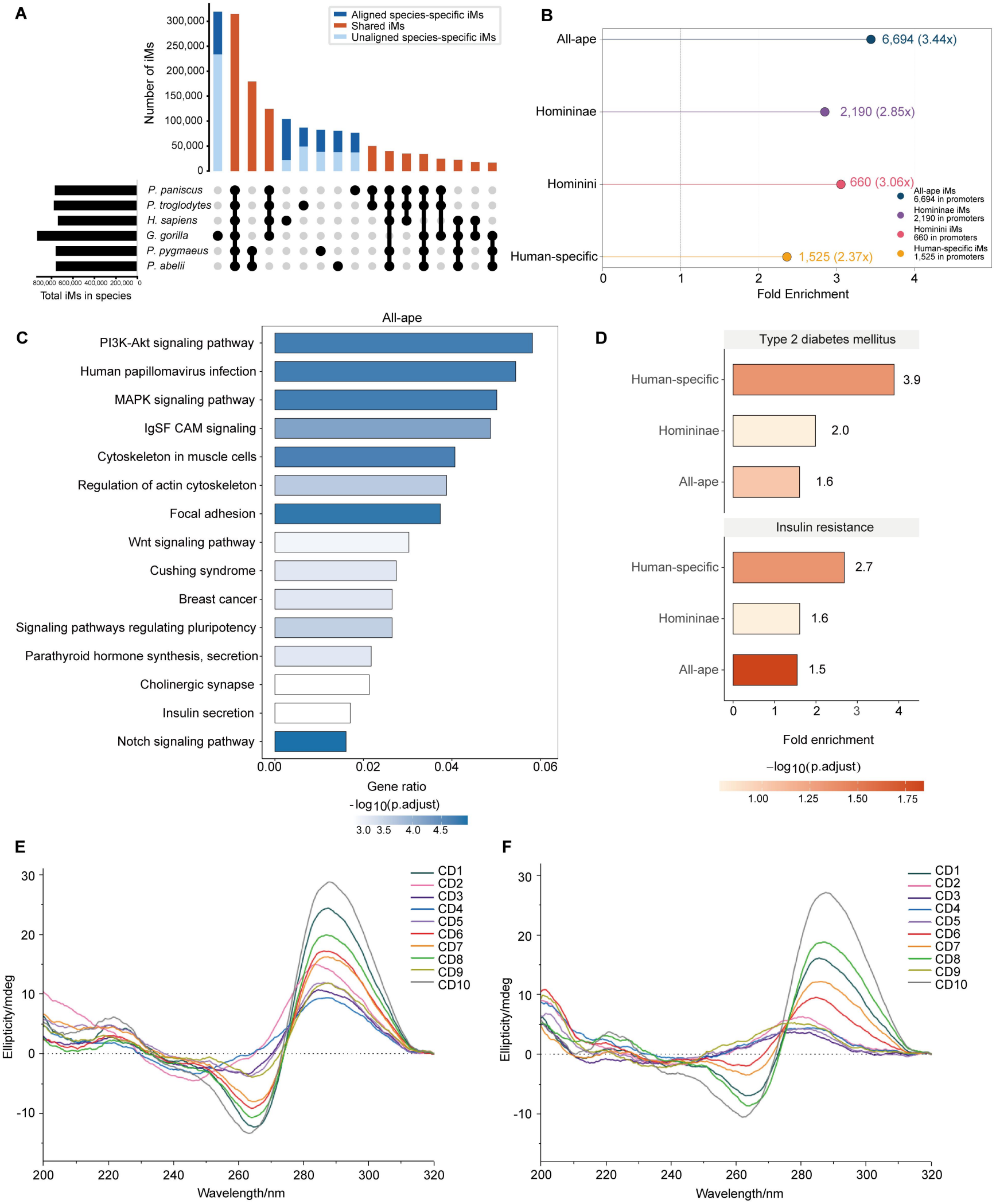
Functional dichotomy between shared and species-specific putative iMs. (A) Interspecific sharing of iM-forming sequences across six great ape species. The UpSet plot shows the top 17 intersecting patterns, with bar heights indicating the number of shared iMs. (B) Enrichment of iMs in promoter regions (defined as 1 kb upstream of transcription start sites) across different evolutionary groups. Fold enrichment is calculated relative to genomic background. (C) Top enriched KEGG pathways for genes associated with conserved (all-shared) iMs, highlighting their involvement in core cellular processes. (D) Enrichment of type 2 diabetes mellitus and insulin resistance pathways across different evolutionary groups, revealing the specific association of human-specific iMs with metabolic disease pathways. (E) CD spectra of representative iM-forming sequences, at 10 µM DNA in 10 mM sodium cacodylate, 100 mM potassium chloride at pH 5.50. (F) CD spectra of representative iM-forming sequences, at 10 µM DNA in 10 mM sodium cacodylate, 100 mM potassium chloride at pH 7.00.

All groups showed significant enrichment in promoter regions (1 kb upstream of TSS), and the strength of enrichment was generally higher in older groups; all-ape shared iMs showed the strongest enrichment and human-specific iMs the weakest (Fig. 4B). This pattern parallels findings for G4s and cis-regulatory elements more broadly and is consistent with the expectation that the oldest elements have been subject to the longest period of purifying selection at regulatory positions[9]. Human-specific iMs also showed significantly higher predicted structural stability than all-ape shared iMs (Supplementary Fig. S14), extending the stability–age inversion already noted in the mammalian analysis above.

KEGG enrichment revealed a functional split. All-ape shared iMs were enriched in PI3K–Akt, MAPK, focal adhesion and actin-cytoskeleton pathways, whereas human-specific iMs were enriched in metabolic disease pathways, including type 2 diabetes and insulin resistance (Fig. 4C,D). This dichotomy is consistent with the broader observation that evolutionarily ancient regulatory elements concentrate disease heritability far more than younger ones[66]. That human-specific iMs nonetheless cluster near disease-associated loci suggests that the recent regulatory innovations may also be costly. To assess whether these elements have been shaped by recent selection, we compared their allele frequency spectrum with a genome-wide background set using the 1000 Genomes Project (Phase 3, GRCh38)[55]. Across 80,808 human-specific iM loci with polymorphisms, the minor allele frequency distribution did not differ significantly from that of random genomic sites (Wilcoxon rank-sum test, *P* = 0.387; mean MAF ≈ 0.025 for both groups), indicating that these elements are consistent with neutral drift rather than recent positive or purifying selection (Supplementary Fig. S15).

To further test whether selection acts on the folding-critical regions of these iM groups, we compared stems and loops using HKA tests[51] and PhyloFit[53]. HKA tests revealed that stems are consistently more constrained than loops across all three primate groups (OR = 1.19–1.35; 95% CI excluding 1). Both stems and loops showed stronger constraint relative to 4FD sites, with stems exhibiting the strongest signal (stem vs 4FD: OR = 4.59–5.59; loop vs 4FD: OR = 3.41–4.48; Supplementary Fig. S16). PhyloFit analysis further demonstrated that stems evolve at significantly slower rates than loops, with stem/loop branch length ratios ranging from 0.196 to 0.444 (Supplementary Fig. S17).

### Circular dichroism spectroscopy validates iM folding capacity

To experimentally validate the folding potential of our predicted iMs, we performed CD spectroscopy on ten representative sequences: two from each of the four great ape groups and two from the upstream/downstream regions of diabetes-related genes (CD1-10; Table S4; Supplementary Figs. S18 and S19). All tested sequences displayed characteristic iM spectra at pH 5.5 with positive bands at 288 nm, confirming their ability to fold into iM conformations *in vitro* (Fig. 4E). Many of the sequences also demonstrated their ability to fold very strongly, even at pH 7.0 (CD1, CD6, CD7, CD8 and CD10; Fig. 4F; Supplementary Fig. S19). These results provide direct biochemical evidence that our computationally predicted iMs possess folding capacity.

### Human promoter putative iMs show the strongest gene association

Fine-scale analysis of the ±1 kb region around TSS revealed that all great apes share a putative iM enrichment peak upstream of the TSS. Humans, however, showed a distinct bimodal distribution, characterised by an upstream peak and an additional peak on the template strand downstream of the TSS (Fig. 5A; Supplementary Figs. S20-S23). The enrichment of G4/iM near mammalian promoters is itself a mammal-specific feature; the template-strand downstream peak appears to be a further, human-specific elaboration[58,67,68].

**Fig. 5.**
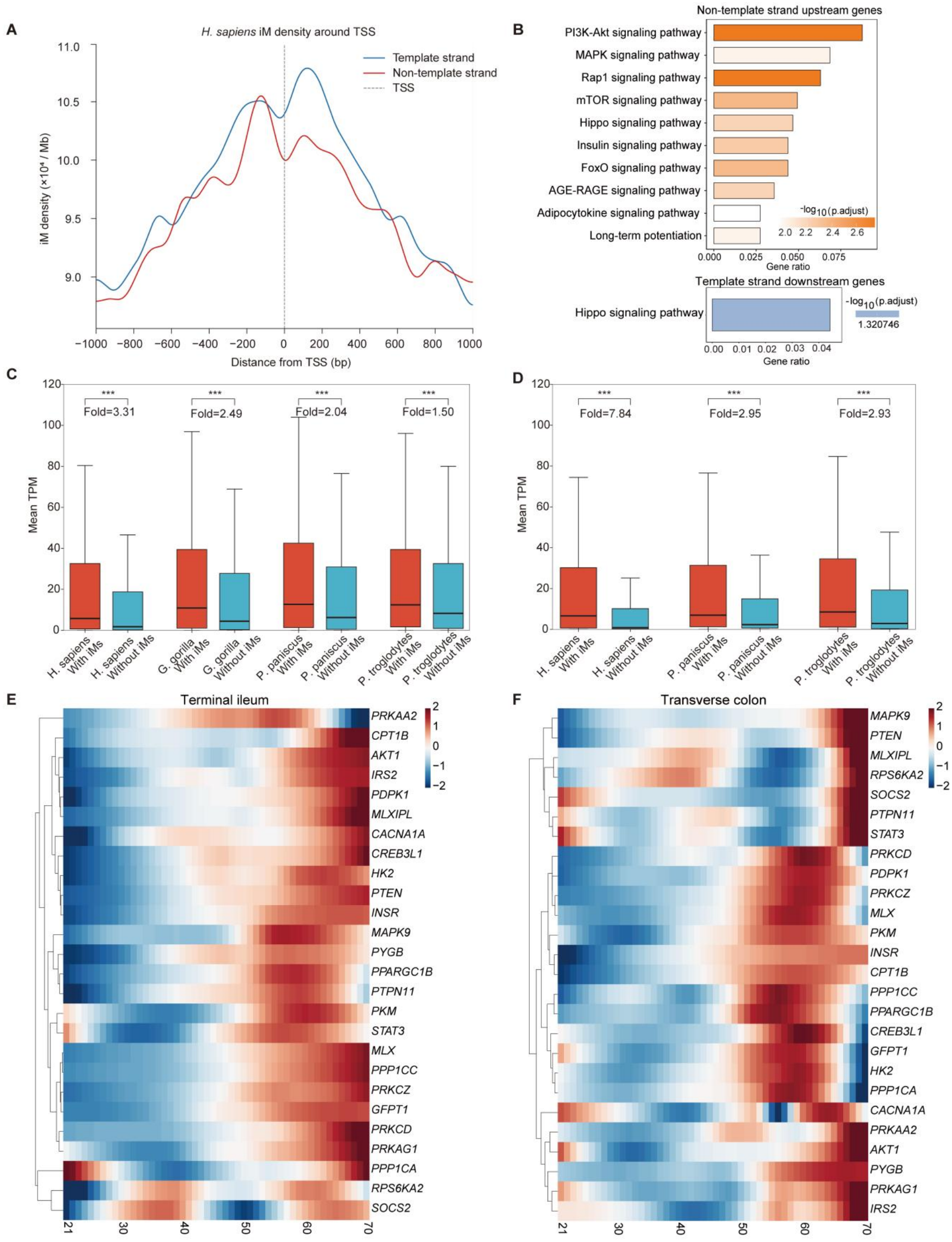
Human putative iMs exhibit unique architecture and expression linkage. (A) Human-specific bimodal distribution of iMs around transcription start sites (TSS). Meta-profiles show iM density on template and non-template strands within ±1 kb of TSSs for human. The human profile is uniquely characterised by a major downstream peak on the template strand. (B) KEGG pathway enrichment analysis for genes associated with iMs located on the template strand downstream of TSS (bottom) and the non-template strand upstream of TSS (top). Representative enriched pathways are shown for each category. (C–D) Bar plots comparing gene expression levels (mean TPM) between genes with and without iMs in their promoter regions across human and other great ape species in neuronal cells (c) and mature prefrontal cortex tissue (d). \*\*\**P* < 0.001 (two-sided Wilcoxon rank-sum test). Fold changes (median with iMs / median without iMs) are indicated above the bars. (E–F) Heatmaps showing age-dependent expression changes of 26 core genes in the terminal ileum (e) and transverse colon (f). All 26 genes carry high-stability promoter iMs (iM score ≥ 0.5, within ±500 bp of TSS) and are annotated to type 2 diabetes or insulin resistance pathways. Expression *Z*-scores (capped at [−2, 2]) are shown across ages (20–70 years). Genes are ordered by hierarchical clustering.

The two peaks were associated with distinct functional signatures. Genes with non-template-strand upstream putative iMs showed broadly dispersed functional associations (Fig. 5B, top). By contrast, genes harbouring template-strand downstream putative iMs were highly enriched in the Hippo signalling pathway (Fig. 5B, bottom), a cascade that governs organ size and cell proliferation[69].

In the great apes represented in the available datasets—human, chimpanzee, bonobo and gorilla in iPSC-derived neurons (GSE120271), and human, chimpanzee and bonobo in adult prefrontal cortex (GSE127898)—genes with promoter putative iMs were expressed at significantly higher levels than genes without (Fig. 5C,D). The effect was numerically largest in humans: median expression was 3.31-fold higher in neurons and 7.84-fold higher in prefrontal cortex (both *P* < 10⁻¹⁶, two-sided Wilcoxon rank-sum test). In the other great apes, the effect sizes were smaller (1.50–2.49-fold in neurons and 2.93–2.95-fold in prefrontal cortex; *P* < 0.001 for each comparison). Notably, this human-most-pronounced transcriptional enhancement is also evident in the gut: genes with high-stability promoter iMs linked to type 2 diabetes and insulin resistance are coherently up-regulated in the terminal ileum and transverse colon during ageing (Fig. 5E,F).

ATAC-seq data are consistent with the preferential localisation of TSS-proximal iMs in open chromatin (Supplementary Fig. S24). iMab CUT&Tag peaks within ± 1 kb of TSS showed 97.3% overlap with ATAC-seq, and predicted high-confidence iM peaks within ±1 kb of TSS showed 65.9% overlap. Re-analysis of published CUT&Tag data further revealed that iM-only peaks near TSS are associated with elevated gene expression (Supplementary Fig. S25).

## Discussion

Two opposing selective pressures shape non-canonical DNA structures in genomes: the regulatory function they provide and the genomic instability they cause. Our analysis of putative iMs across the tree of life shows that this tension leaves a measurable evolutionary signature. Rather than passive by-products of nucleotide composition, putative iMs show opposite net departures from neutral expectation, preferentially maintained in eukaryotic genomes, depleted in prokaryotes, and scaling in density with biological complexity to peak in mammals. Because both enrichment and depletion are measured against genome-specific null models, neither can be attributed to base composition alone. The two domains are not drifting in the same direction at different rates, rather, they deviate from neutral expectations in opposite directions, consistent with differences in how effectively selection acts on iM-forming sequences in each. That this enrichment rises in punctuated steps, coinciding with the origins of the eukaryotic cell and vertebrate complexity, suggests that iMs have been repeatedly recruited as genomes grew in regulatory sophistication, rather than accumulating solely through passive expansion of their sequence substrate.

The prokaryote–eukaryote asymmetry invites a mechanistic interpretation grounded in population genetics. Rather than reflecting two unrelated selective forces, it is best understood in terms of broader differences in genome evolution between the two groups, which determine how efficiently selection can act on iM-forming sequences. Prokaryotes typically have large effective population sizes, strong purifying selection and streamlined genomes[71] under such regimes, non-essential secondary structures are rapidly purged. By contrast, eukaryotes have smaller effective population sizes and weaker selection efficiency[72], allowing neutral or weakly beneficial sequences to persist via genetic drift. However, a purely neutral model would not predict the prominent promoter-specific enrichment of putative iMs observed here (Fig. 4B; Supplementary Figs. S20–S23), pointing to local selective retention beyond drift. The asymmetry is therefore most parsimoniously explained by selection acting on iM-forming potential, with its efficacy set by clade-level population-genetic context. Our genome-wide null models correct for base composition, but they cannot fully disentangle the contributions of mutation bias, drift and selection; we acknowledge that all three forces may have contributed, and that comparative genomic data alone cannot conclusively separate them.

Unexpectedly, however, the relationship between iM conservation and structural stability runs counter to intuition. Primate-specific iMs exhibit the highest predicted folding stability, while the most ancient and conserved iMs are structurally the weakest. This inverse gradient is reminiscent of the stability–conservation trade-off reported for G4s across hundreds of species, and it admits a straightforward interpretation: long-term purifying selection has preferentially removed the most stable, and potentially most mutagenic[62], iM variants, retaining those whose folding strength suffices for regulatory function without imposing high costs on genome integrity. The primate-specific set, being young, has not yet undergone this filtering. In that sense, the most recently arisen iMs resemble the “frozen accidents” described for *de novo* genes[70]: coincidentally functional sequences that have survived initial purging, but whose long-term fate remains uncertain.

The chromosome-level conservation of iM landscapes across great apes reinforces the conclusion that iM positioning is not random. Outside a few lineage-specific exceptions, most notably the extreme density on human chromosome 22, which likely reflects the segmental duplications and rDNA-adjacent repeats characteristic of acrocentric chromosomes[73,74], iM densities fall within a narrow band across orthologous chromosomes that has been maintained for approximately 15 million years. A comparable chromosomal conservation has been reported for predicted G4s in T2T great ape assemblies[43], suggesting that both classes of non-B structure are subject to similar positional constraints, whether imposed by GC content, gene density, replication timing, or a combination of these factors. Gorilla also shows an unusually high fraction of lineage-specific putative iMs (33% of its total, compared with 9– 13% in other apes, Fig. 4A). While the gorilla genome is the largest among the six species (3.55 Gb), genome size alone does not fully account for this excess, as its iM density per megabase also deviates from the otherwise narrow range across apes (Fig. 3B). This density anomaly likely stems from the lineage-specific expansion of C-rich repetitive elements in the gorilla genome[75], which disproportionately elevates the local density of putative iMs.

Against this backdrop of conservation, humans have evolved at least three distinguishing features in their iM regulatory network. First, the bimodal distribution of putative iMs around transcription start sites, with peaks on both the non-template strand upstream and the template strand downstream, is absent in other great apes. The upstream peak is shared across mammals and is consistent with earlier reports of G4/iM enrichment at promoters. The downstream peak appears to be a human-specific elaboration whose mechanistic basis remains unclear but may relate to transcriptional elongation[18,76]. Second, genes harbouring these downstream putative iMs are enriched in the Hippo signalling pathway, whose signalling output couples growth cues to cell proliferation and organ size and has been implicated in the expansion of the primate neocortex[77]. Whether iMs contribute directly to the fine-tuning of Hippo pathway genes or merely co-occur with other regulatory innovations at these loci cannot be resolved from genomic data alone. Third, the positive association between promoter iMs and gene expression is numerically stronger in humans than in the other great apes represented in the datasets, suggesting that humans show a tighter association between promoter iMs and transcriptional output, though whether this reflects differences in iM stability, chromatin context, or trans-acting factors remains an open question. Although iM and G4 sequences overlap at the sequence level, independent experimental evidence demonstrates that iMs possess G4-independent regulatory functions[18,21].

A central implication of these findings concerns the enrichment of human-specific putative iMs near genes involved in type 2 diabetes and insulin resistance. This observation provides genome-wide support for the “blessing and curse” framework proposed for non-B DNA structures: the same structural class that contributes to conserved housekeeping regulation can, in its most recently arisen members, concentrate near disease-associated loci[13]. The finding is not without precedent at the single-locus level, the ILPR iM in the insulin promoter[78] has long been associated with diabetes susceptibility, but our analysis extends this principle to a genome-wide scale. Moreover, our tissue-level expression data strengthen this link functionally: genes with high-stability promoter iMs in these pathways are consistently up-regulated during ageing specifically in the terminal ileum and transverse colon (Fig. 5E,F), two intestinal regions that serve as critical hubs connecting ageing to systemic glucose metabolism[79,80]. iM stability has been causally linked to insulin expression[21], and progressive intracellular acidification during ageing[81] can stabilise iM structures[14], providing a plausible route through which age-dependent pH changes could potentiate the transcriptional activation of these metabolic genes. The neutral frequency spectrum of human-specific putative iMs clarifies their evolutionary status without undermining their functional relevance. Their minor allele frequency distribution is indistinguishable from the genomic background (*P* = 0.387), indicating that these elements have not been subject to strong positive or purifying selection at the population level. Combined with their high structural stability and enrichment near metabolic disease genes, this pattern suggests that many human-specific putative iMs arose through neutral drift but were subsequently recruited for transcriptional regulation. Their youth, however, also means that natural selection has not had sufficient time to purge variants that may inadvertently burden carriers. At the same time, iM formation directly induces spontaneous deletions in human cells[27], and the genomic frequency of dynamic DNA sequences including iMs is inversely correlated with maximum lifespan across 74 mammalian species[82], suggesting that the cumulative mutagenic burden of these structures may constrain longevity. This duality need not be paradoxical: if the functional benefits of iM-mediated regulation outweigh the disease costs on average, natural selection would retain these elements even at some fitness expense, much as the high loss rates of *de novo* genes do not prevent a subset from becoming fixed and essential[70].

Our biochemical experiments further strengthen the structural basis of these genome-wide evolutionary patterns. UV melting experiments corroborated the predicted stability gradient, with evolutionarily young C3 sequences exhibiting greater thermal stability than ancient, highly conserved C1 sequences (Supplementary Figs. S8-S10). Complementary CD spectroscopy confirmed the folding capacity of representative putative iMs, several of which retained pronounced structural signatures even at neutral pH (Supplementary Figs. S18 and S19). Together, these findings provide direct biochemical support for our computational predictions and highlight the intrinsic structural potential encoded within genomic sequences. In native cellular environments, the manifestation of this structural potential is likely to be dynamically modulated by local pH, chromatin accessibility, DNA supercoiling and protein interactions, providing additional layers of regulatory flexibility. Our genome-wide analyses therefore establish an evolutionary framework for understanding how sequence-encoded iM-forming potential has been shaped across lineages, while future studies integrating *in vivo* structural mapping with targeted functional assays will offer exciting opportunities to uncover the context-dependent regulatory roles of these elements.

More broadly, our findings suggest that the regulatory benefit and the mutagenic cost of a non-B DNA structure are not independent traits that selection can optimise separately, but two expressions of one biophysical property, the capacity to fold. Selection can shift where a genome sits along this trade-off, as the stability gradient from ancient to primate-specific iMs attests, but it cannot abolish the trade-off itself without surrendering the regulatory function that makes these structures useful. In the human lineage, the youngest iMs capture this tension in real time: recruited for regulatory innovation, enriched near metabolic disease genes, and not yet old enough for selection to have weighed their costs. Although our analyses rest on computationally predicted iMs and largely correlative associations that require functional validation *in vivo*, the patterns hold across tens of thousands of species, multiple frameworks and independent datasets. iMs thus emerge as a tractable system for studying how the regulatory and mutagenic faces of non-canonical DNA are balanced over evolution. Looking ahead, the convergence of high-throughput structure mapping with AI foundation models trained not just on sequence but on structure and evolutionary history, may transform how we study problems like this one. Emerging genome foundation models and DNA language models such as Evo[83], together with sequence-to-function models such as AlphaGenome[84] hold particular promise for contextualising iM folding predictions within native regulatory landscapes, disentangling sequence effects from structural functions, and enabling higher-resolution evolutionary inference. Such technologies may eventually help us better understand the regulatory and mutagenic balance of a structure from its genomic context, and predict how perturbing it—pharmacologically or through ageing-related changes in cellular chemistry— might tip that balance. The question is no longer whether non-canonical structure shapes genome evolution, but how precisely we can learn to anticipate the trade-offs it imposes. More practically, because iM formation is sequence-encodable and now predictable from sequence alone, iM propensity could be treated as a programmable design parameter in bottom-up genome construction, including the current efforts to design and chemically synthesise artificial chromosomes, where C-rich regulatory elements must be retained for function yet kept from undermining chromosome stability.

## Acknowledgements

*Author contributions*: H.Y., Z.W., Y.D. and H.Z. conceived the study; H.Y., L.N., Y.D. and H.Z. designed the study; L.N. collected, processed and analysed the data; N.A. performed the circular dichroism spectroscopy and UV melting assays; H.Y., Y.D. and H.Z. supervised the process and analyses; H.Y., L.N., N.A., Z.W., Y.D. and H.Z. wrote the manuscript with input from all authors.

## Data availability

All analysis scripts and processed data files generated in this study are publicly available at https://github.com/LeeKom-Niu/iMotifEvolution and archived at Zenodo (https://doi.org/10.5281/zenodo.23315065).

