## Supplemental Figures for "Double-edged DNA structure code in genome evolution"

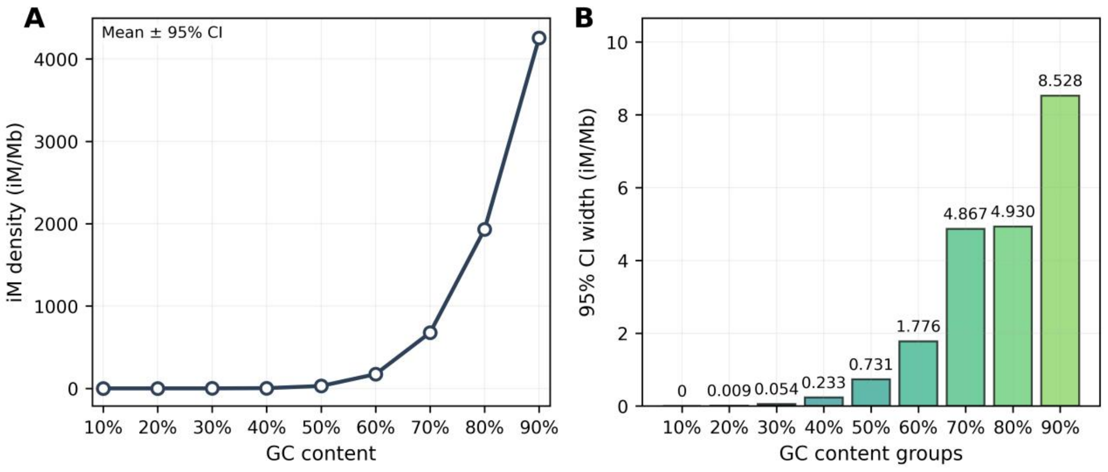


**Figure S1.** Background based on random simulations of nine GC content levels. (A) Mean iM density across GC gradients. (B) 95% CI width across GC groups.

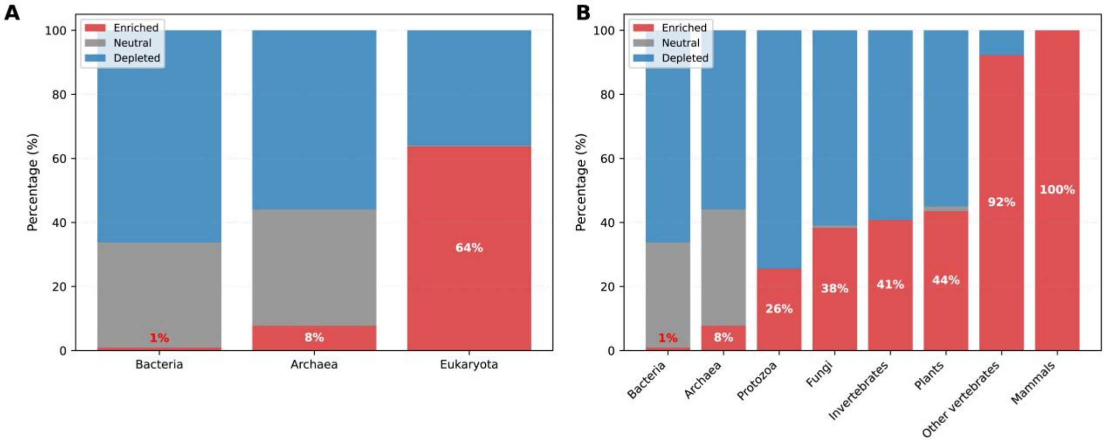


**Figure S2.** Enriched fractions of genomes across domains and subgroups. (A) Major domains (Bacteria, Archaea, Eukaryota). (B) Detailed taxonomic groups for both prokaryotes and eukaryotes. Colors denote enriched (red), neutral (gray), and depleted (blue) states.

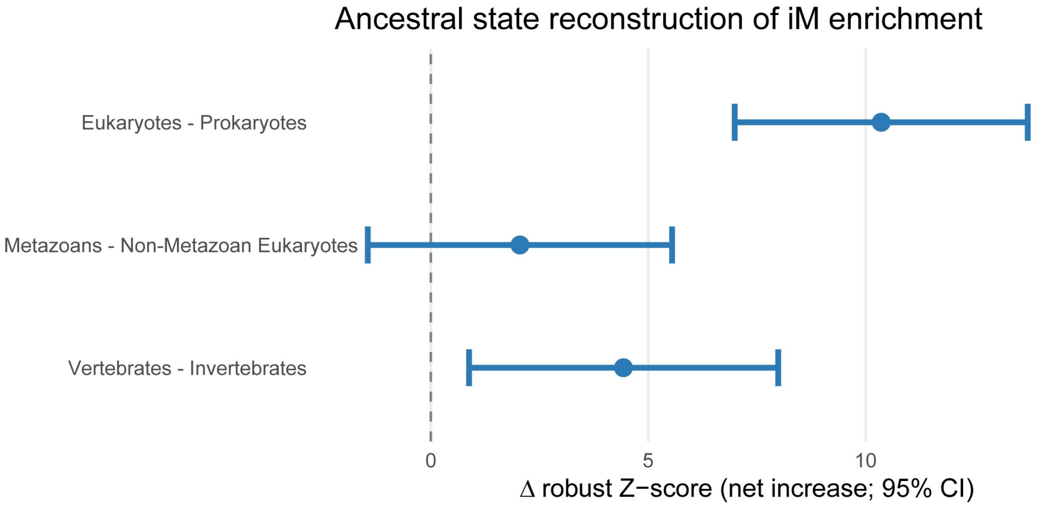


**Figure S3.** Ancestral state reconstruction of putative iM enrichment across key evolutionary transitions.

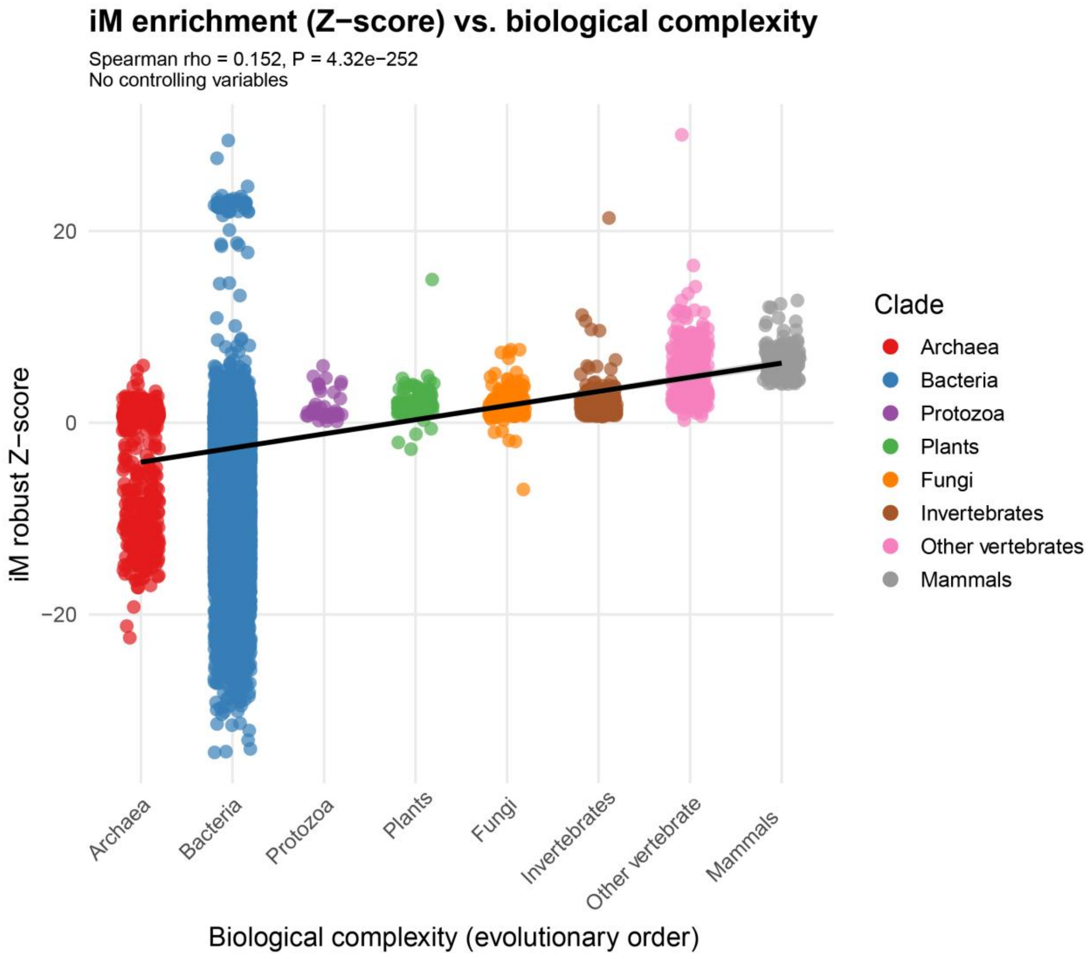



**Figure S4.** Simple Spearman correlation between biological complexity and iM enrichment *Z*-score.

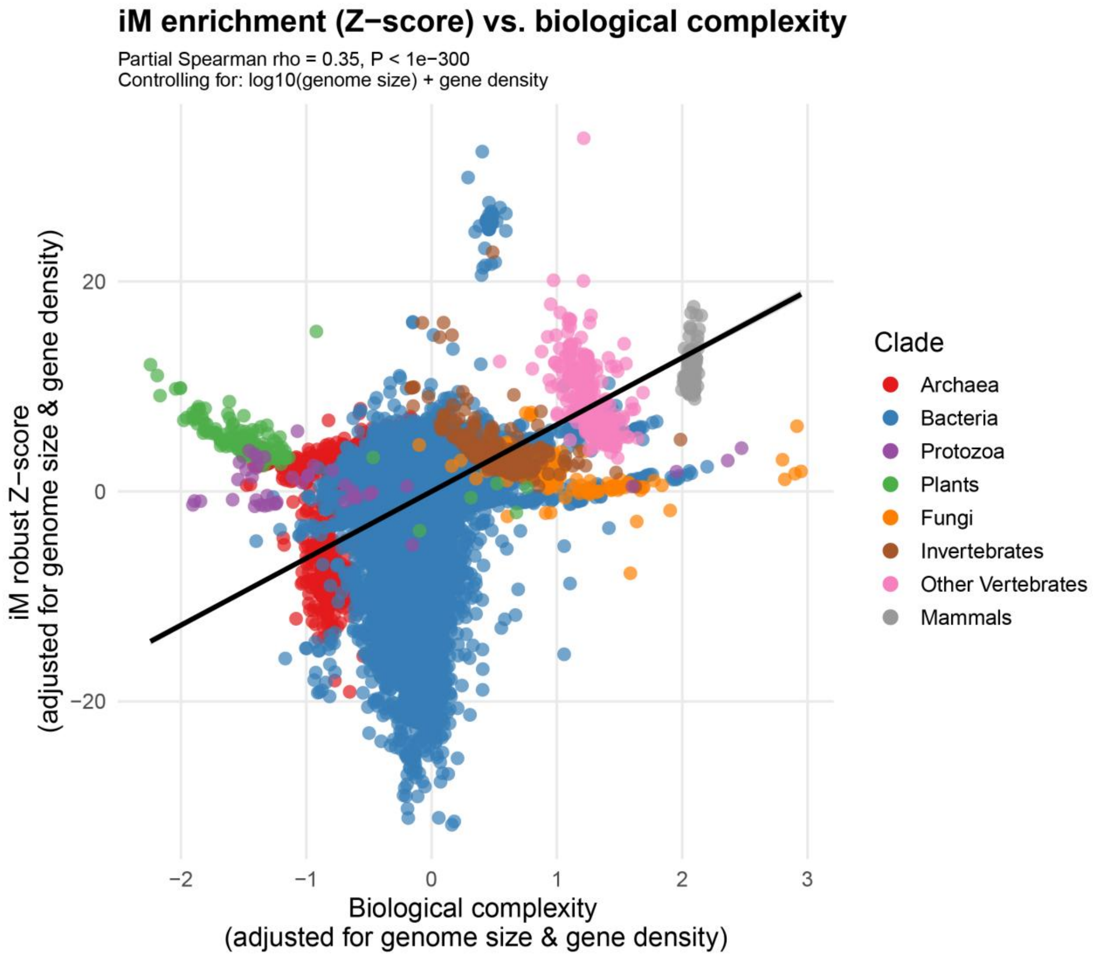


**Figure S5.** Partial correlation between biological complexity and iM enrichment *Z*-score after adjusting for genome size and gene density.

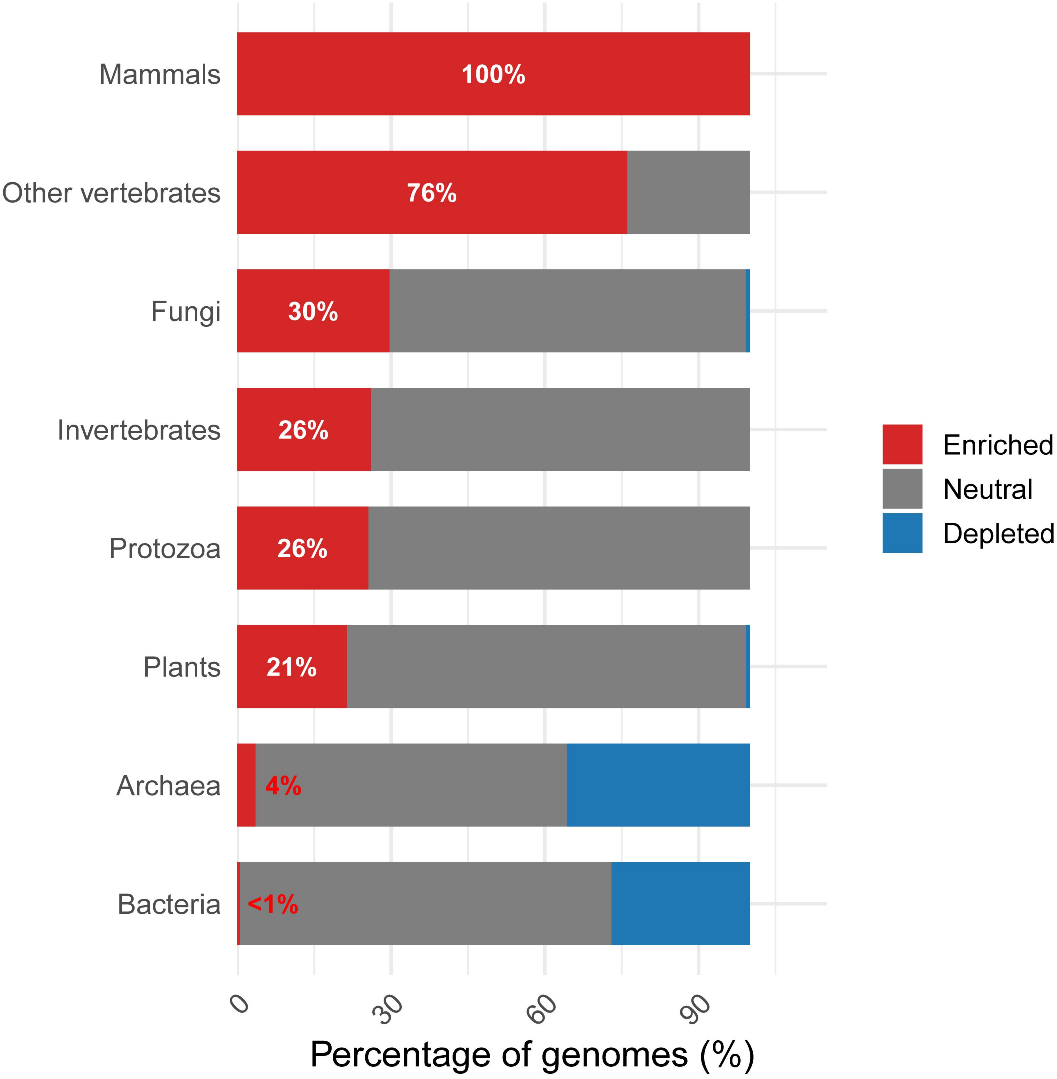


**Figure S6.** FDR multiple-testing correction does not alter the core enrichment–depletion asymmetry: all mammalian genomes remain enriched, while most prokaryotic genomes remain neutral or depleted.

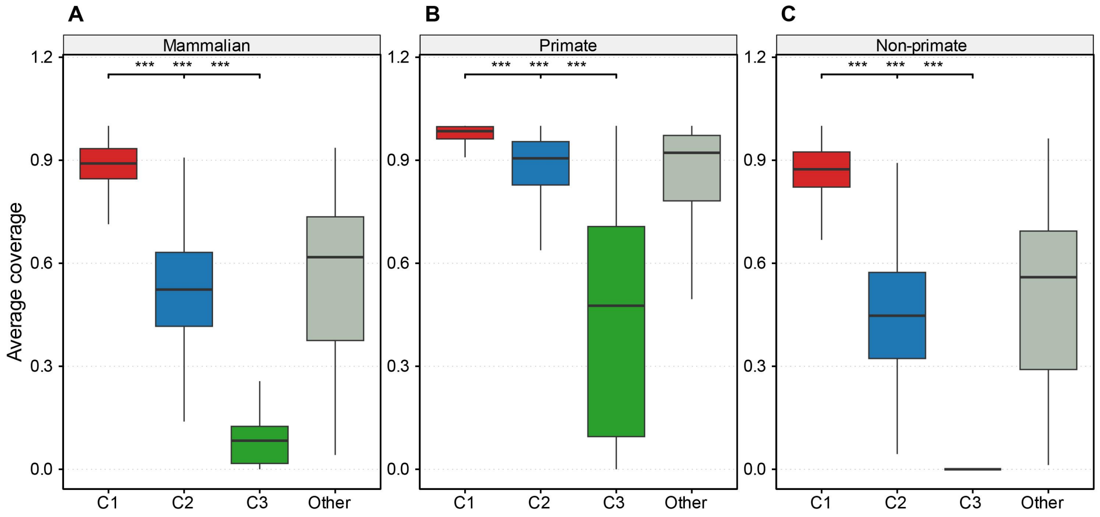


**Figure S7.** Average iM coverage across 42 primate and 198 non-primate mammals. Panels: (A) Mammalian, (B) Primate, (C) Non-primate. Points, mean coverage per iMotif; boxes, median/IQR. Median coverage (primates/non-primates): C1 98.5/87.4, C2 90.6/44.7, C3 47.6/0 (≥75% of C3 zero in non-primates). ***$P < 0.001$, Wilcoxon $P < 2.2e-16$.

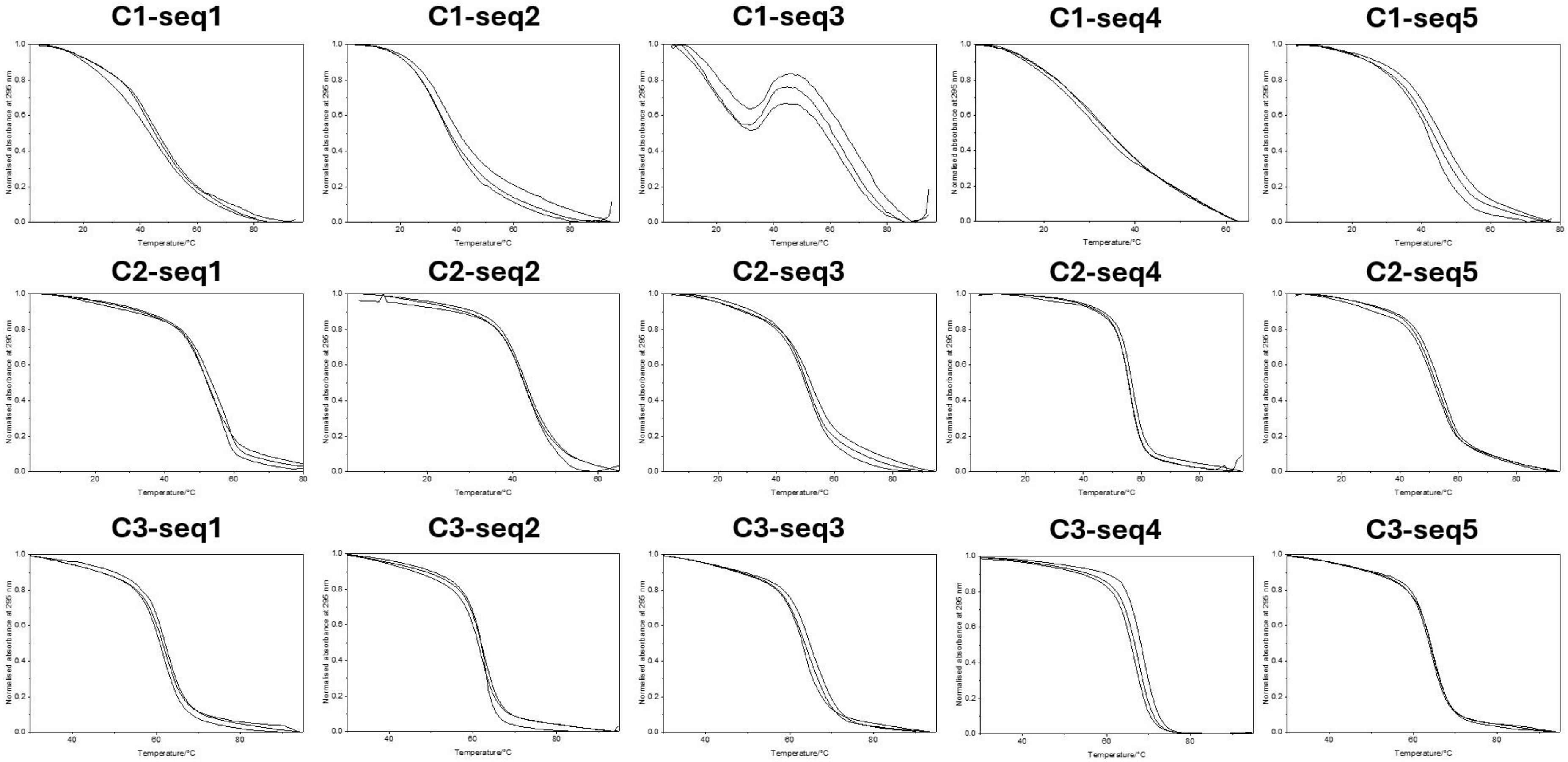


**Figure S8.** UV melting transitions of C1, C2 and C3 sequences presented as normalized absorbance at 295 nm. 2.5 µM DNA in 10 mM sodium cacodylate, 100 mM potassium chloride at pH 5.50.

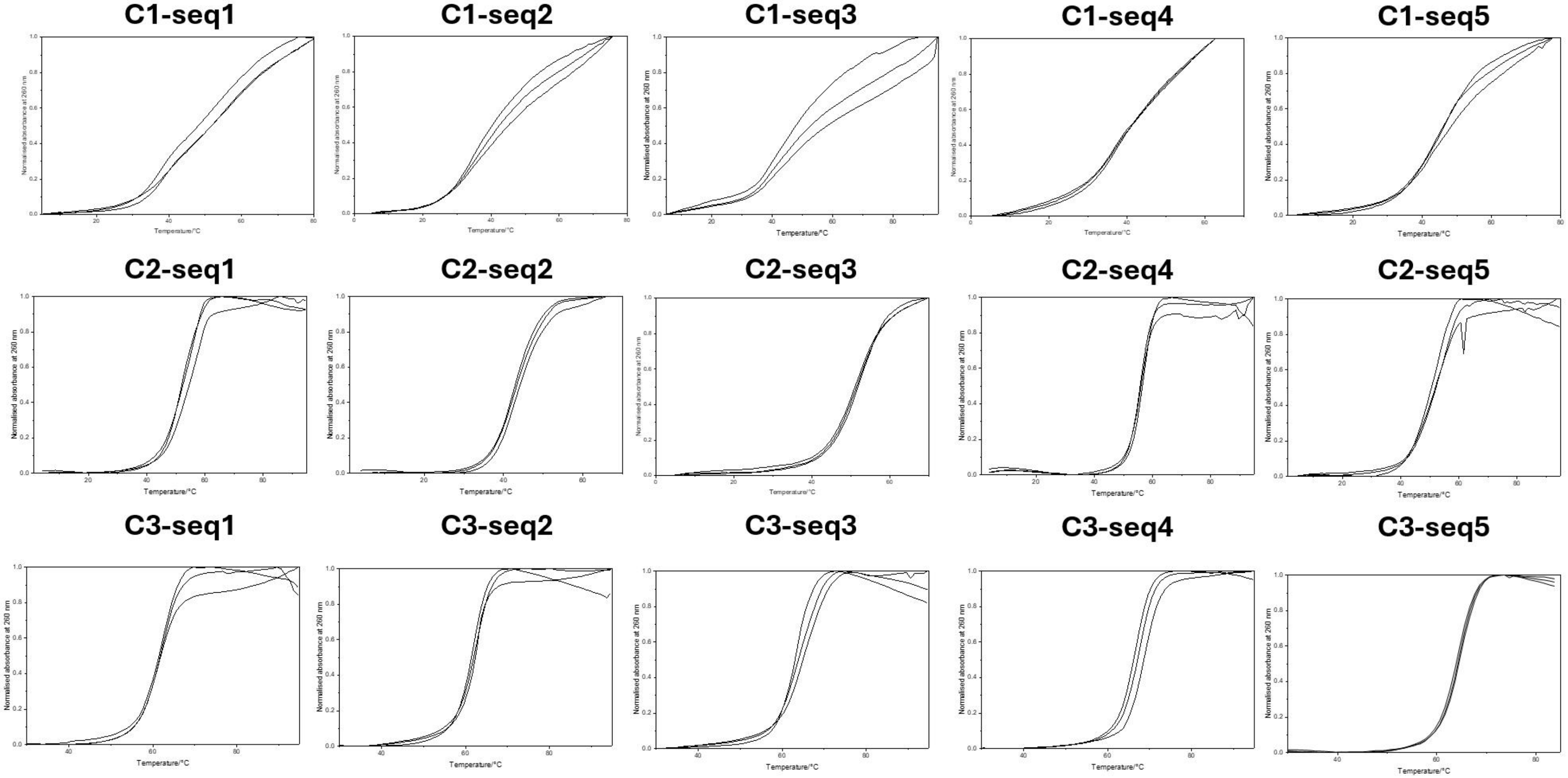


**Figure S9.** UV melting transitions of C1, C2 and C3 sequences presented as normalized absorbance at 260 nm. 2.5 µM DNA in 10 mM sodium cacodylate, 100 mM potassium chloride at pH 5.50.

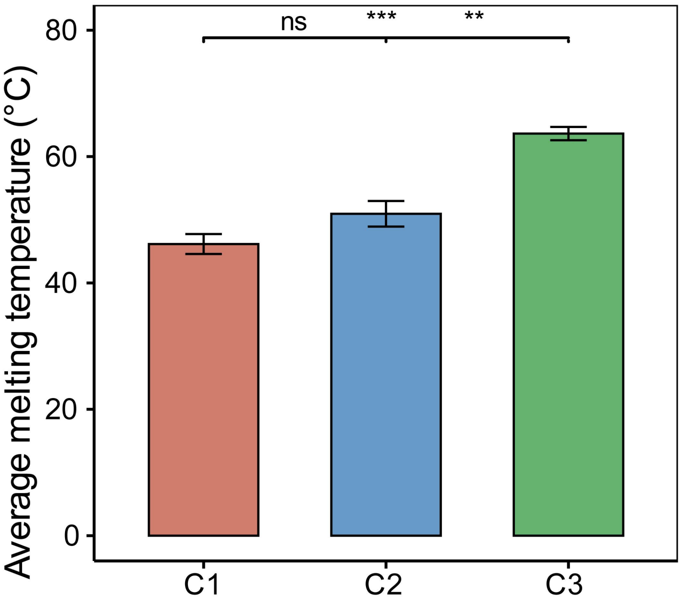



**Figure S10.** Average 260 nm UV melting transitions of C1, C2 and C3 sequences. Assays: 2.5 µM DNA, 10 mM sodium cacodylate, 100 mM KCl, pH 5.50. ns, $**P < 0.01$, $***P < 0.001$, two-sided Welch’s t-test.

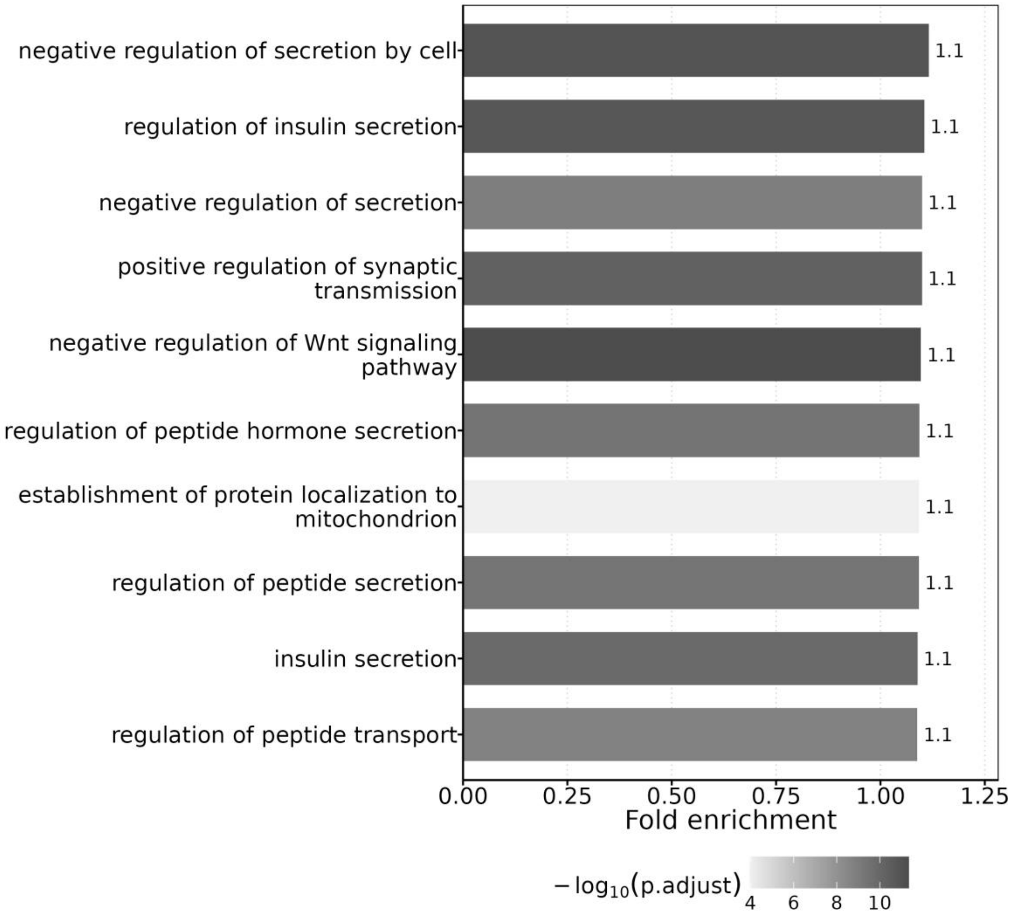


**Figure S11.** GO enrichment analysis (GREAT, GO:BP) for the unclassified putative iM group (“Other”), showing the top enriched terms with minimal fold enrichments (~1.1; FDR < 0.05). No strong functional clustering was observed for this group.

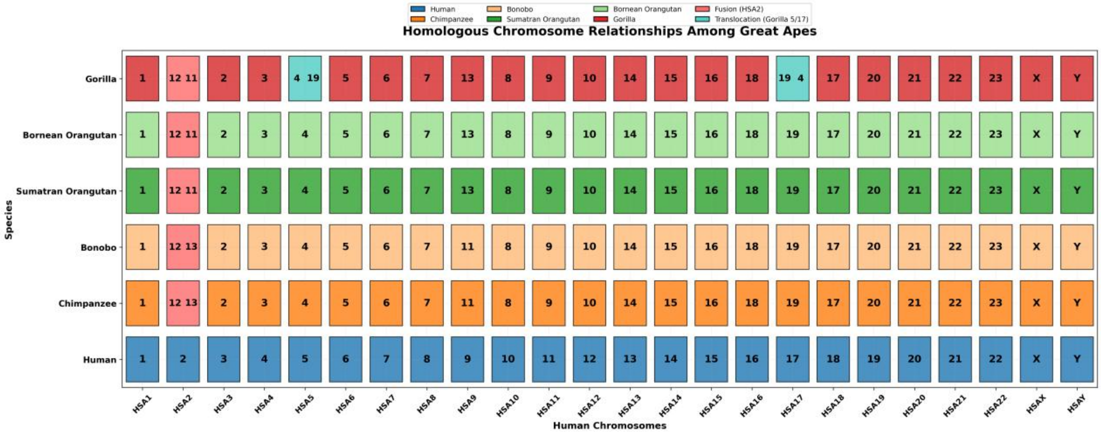


**Figure S12.** Homologous chromosome correspondences among great apes, including chromosomal fusions and translocations.

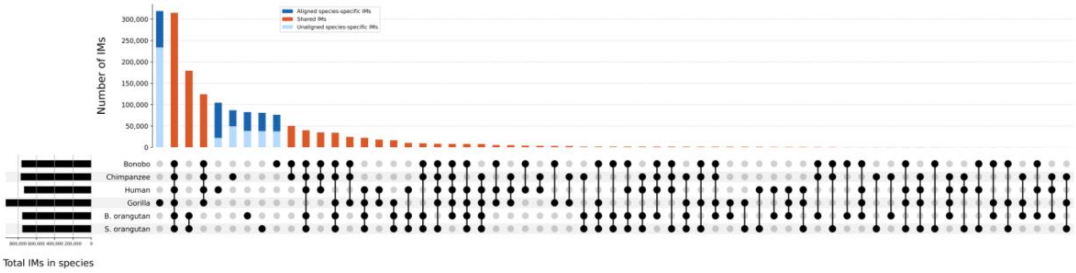


**Figure S13.** Complete map of shared patterns across six great apes.

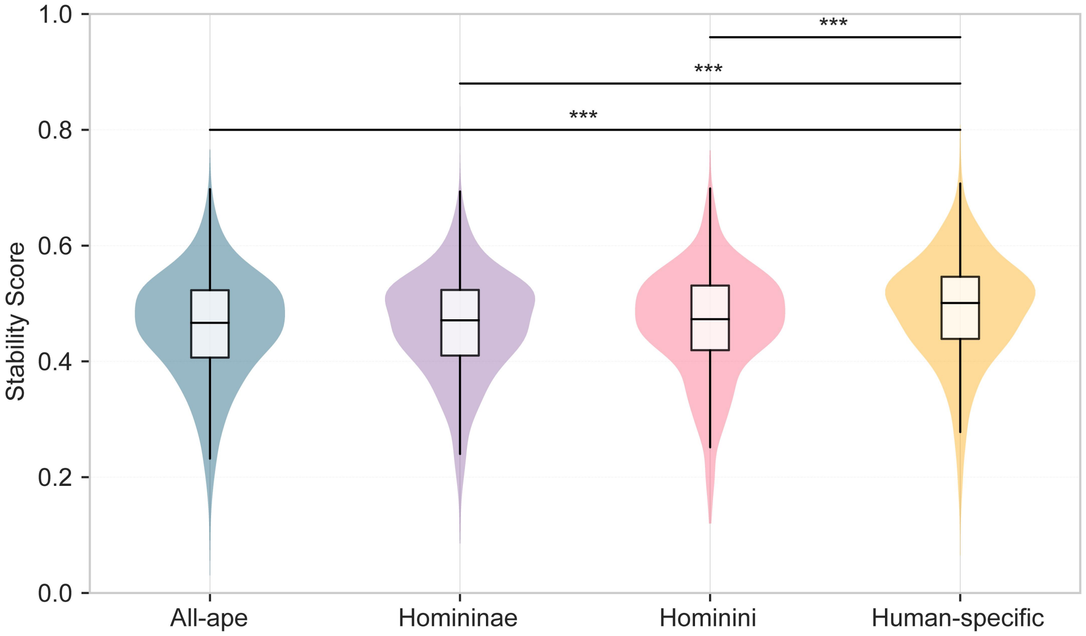


**Figure S14.** Comparison of predicted stability scores of putative iMs in promoter regions across different evolutionary groups, ***$P < 0.001$, two-sided Wilcoxon rank-sum test.

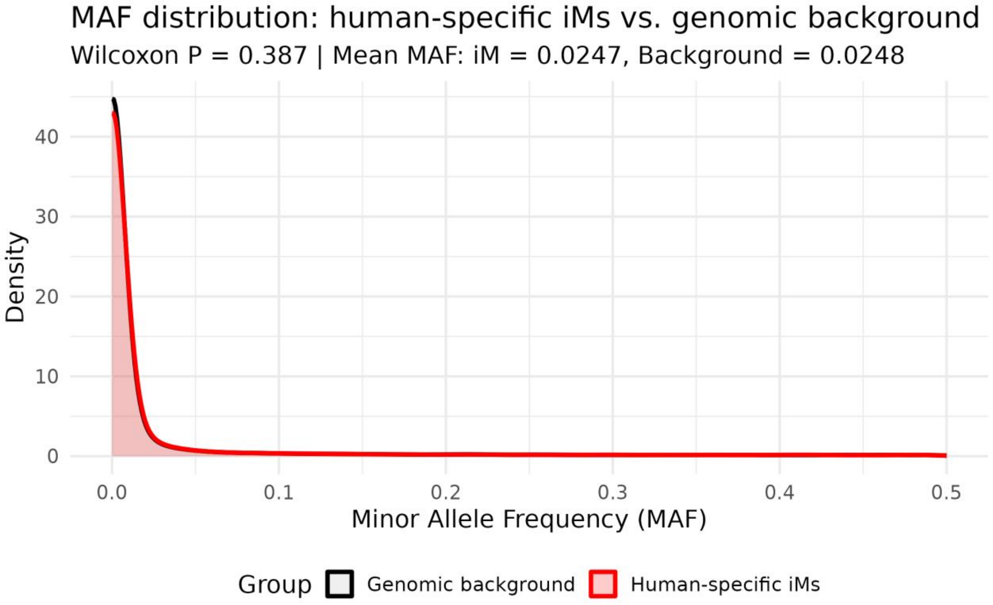


**Figure S15.** Minor allele frequency (MAF) distribution of human-specific putative iM loci compared with the genomic background.

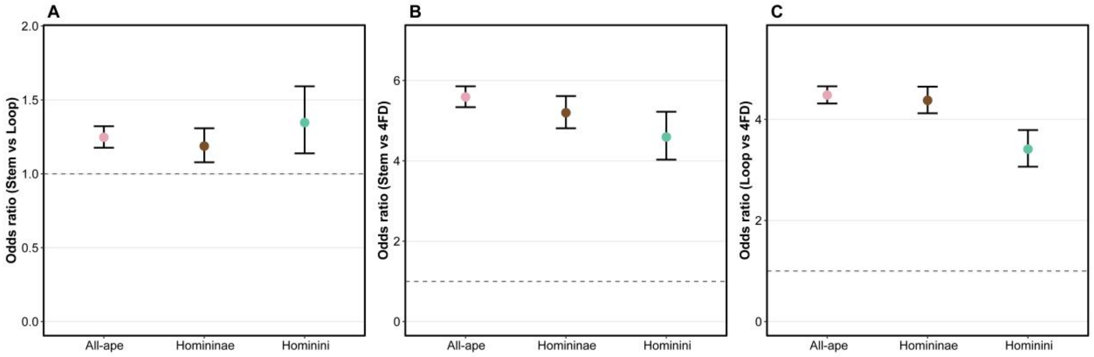


**Figure S16.** HKA tests of stems and loops in promoter-proximal iMs across three primate groups (all-ape, Homininae, Hominini). (A) Stem vs Loop. (B) Stem vs 4FD. (C) Loop vs 4FD. All ORs significantly exceed 1, with stems more constrained than loops (OR = 1.19–1.35) and the strongest signal for Stem vs 4FD (OR = 4.59–5.59).

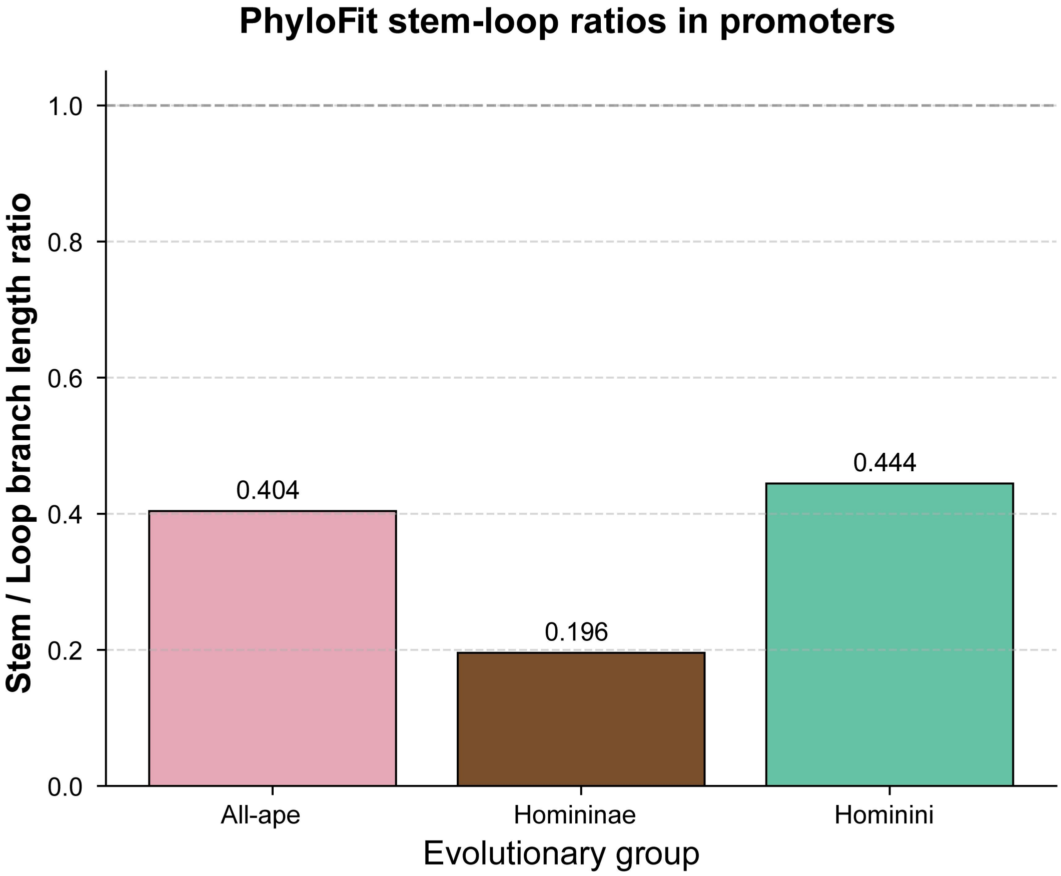


**Figure S17.** PhyloFit stem-loop branch length ratios in promoter-proximal iMs. Bar plot showing stem/loop branch length ratios across three primate groups. All ratios are below 1 (range: 0.196–0.444), indicating slower evolutionary rates in stems than loops.

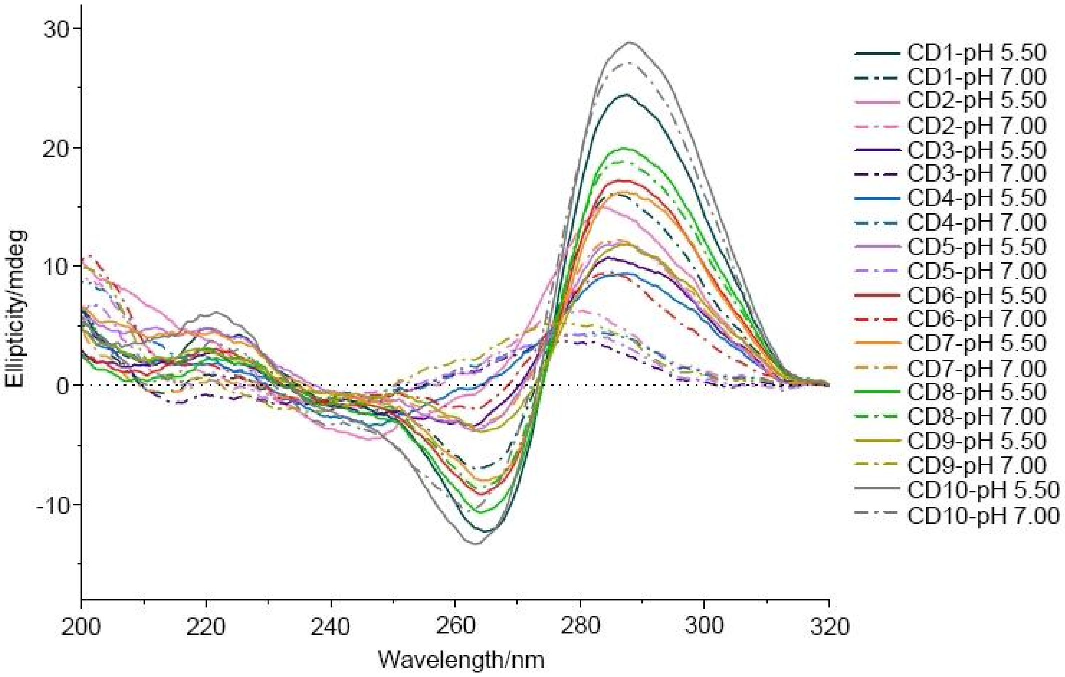


**Figure S18.** Circular dichroism spectra for selected sequences overlaid in a single panel at pH 5.50 and pH 7.00. 10 µM DNA in 10 mM sodium cacodylate, 100 mM potassium chloride at pH 5.50 (solid) and pH 7.00 (dot-dash).

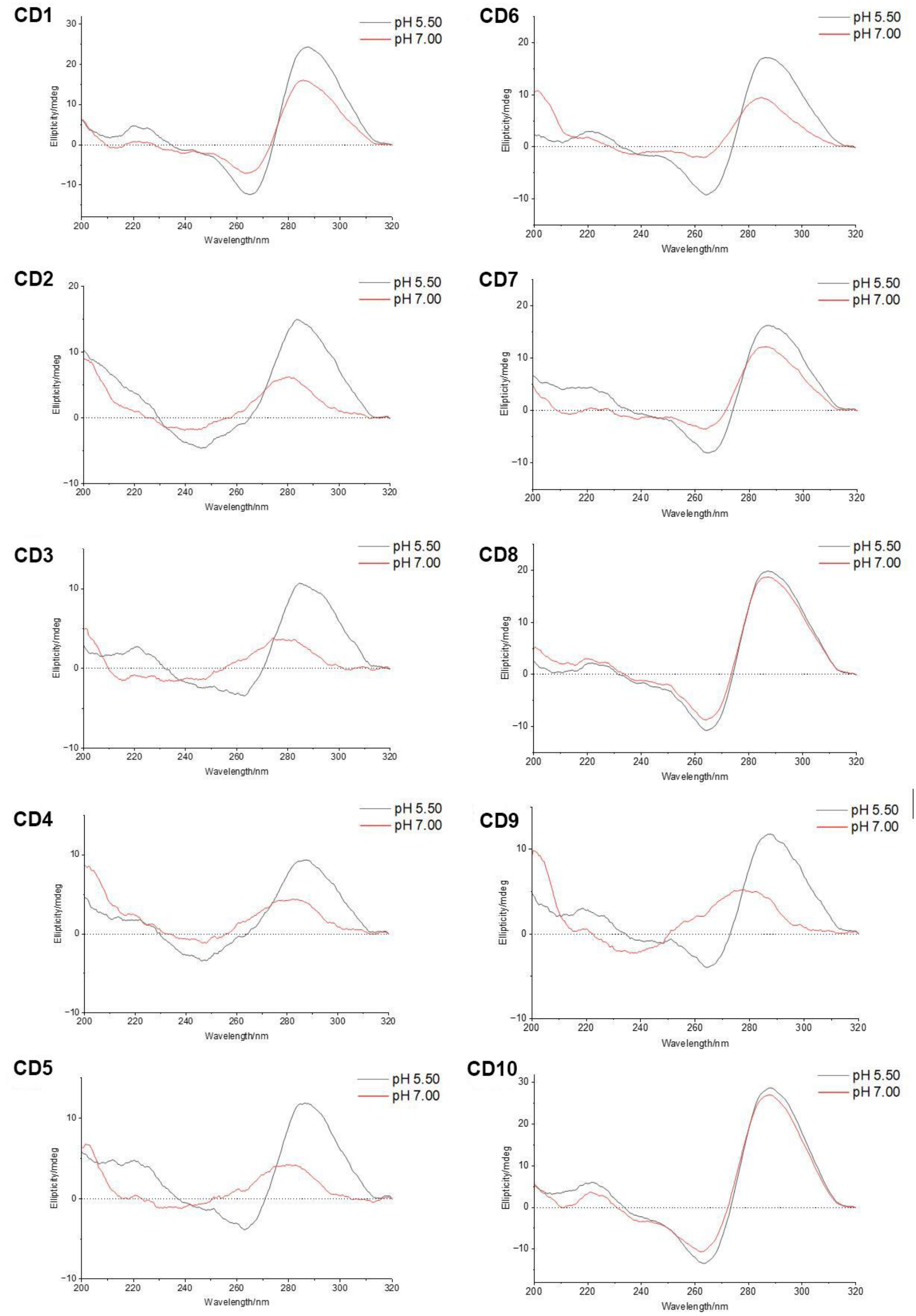


**Figure S19.** Circular dichroism spectra for selected sequences, shown as separate panels at pH 5.50 and pH 7.00. 10 µM DNA in 10 mM sodium cacodylate, 100 mM potassium chloride at pH 5.50 (grey) and pH 7.00 (red).

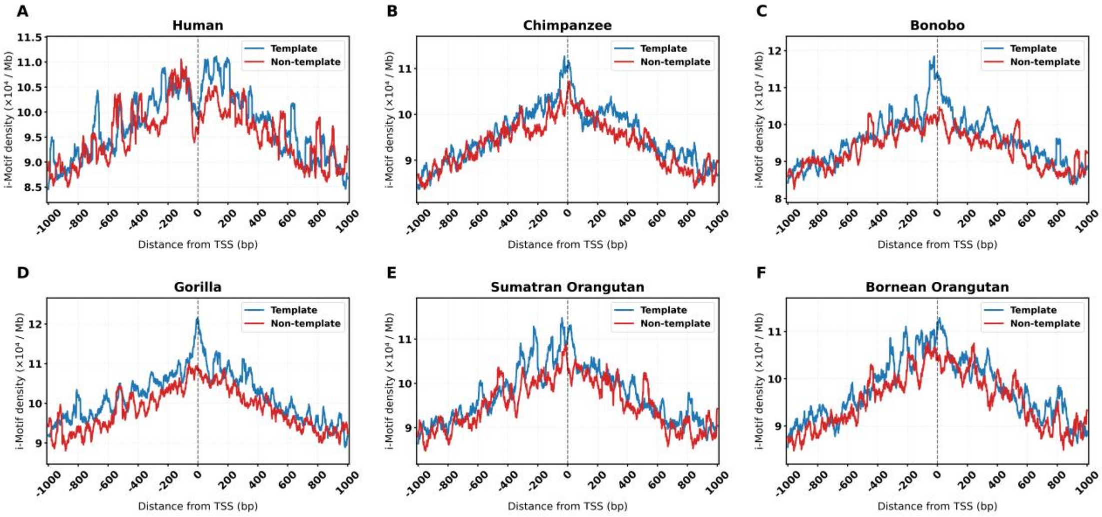


**Figure S20.** Enrichment profiles around TSS regions (±1 kb) in six great apes. (A–F) Human, chimpanzee, bonobo, gorilla, Sumatran orangutan, Bornean orangutan. Human template strand enriched downstream; others upstream.

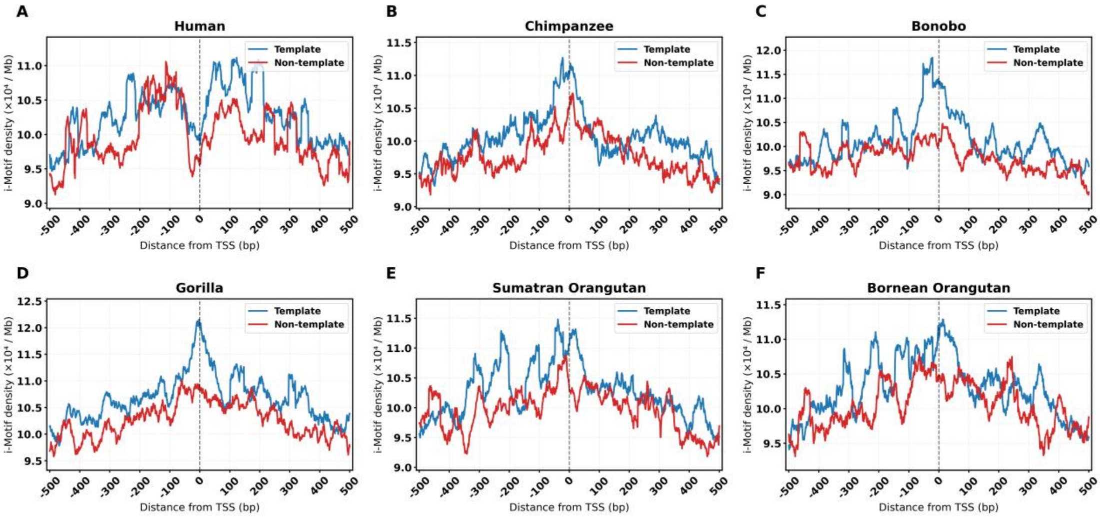


**Figure S21.** Same as Fig. S20 but for ±500 bp window.

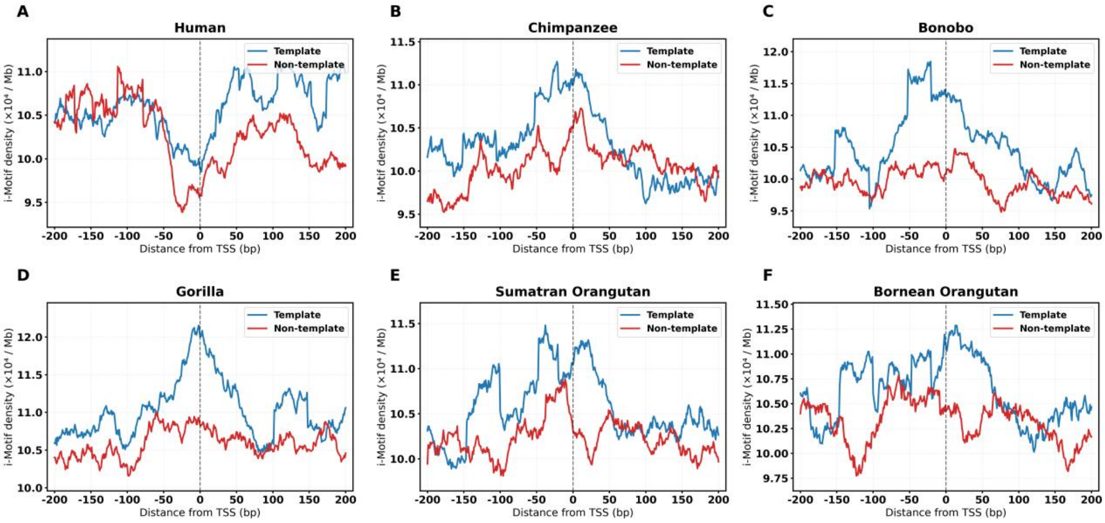


**Figure S22.** Same as Fig. S20 but for ±200 bp window.

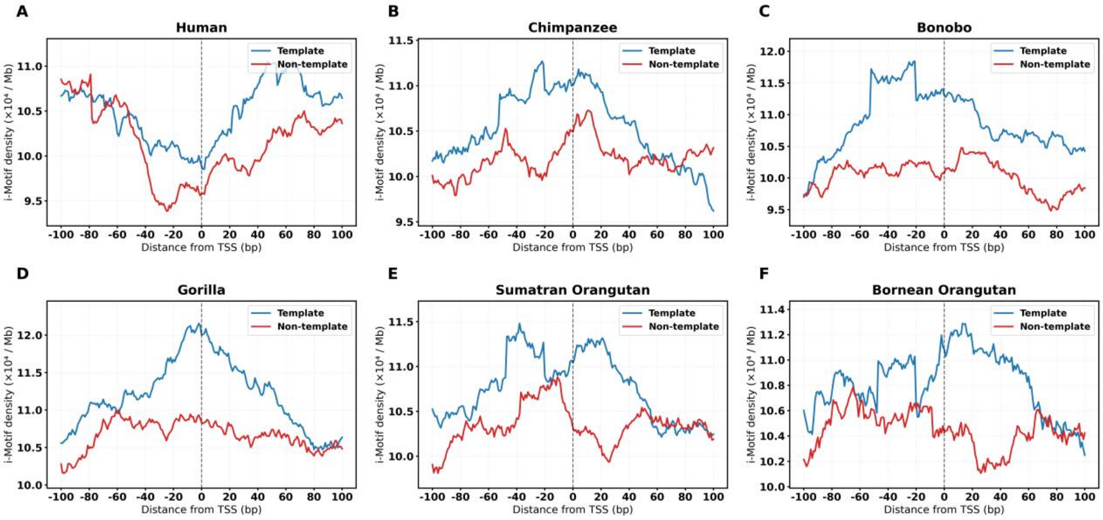


**Figure S23.** Same as Fig. S20 but for ±100 bp window.

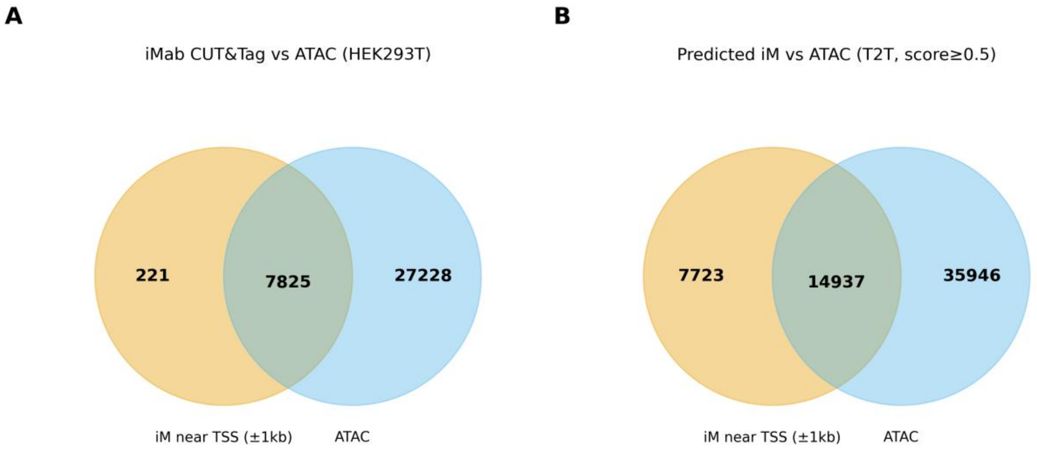


**Figure S24.** ATAC-seq validation of iM annotations near TSS regions. (A) iMab CUT&Tag (HEK293T): 97.3% (7,825/8,046) overlap with ATAC-seq. (B) Predicted high-confidence iMs (T2T, score $\geq$ 0.5): 65.9% (14,937/22,660) overlap. Both confirm that TSS-proximal iMs are preferentially localized in open chromatin.

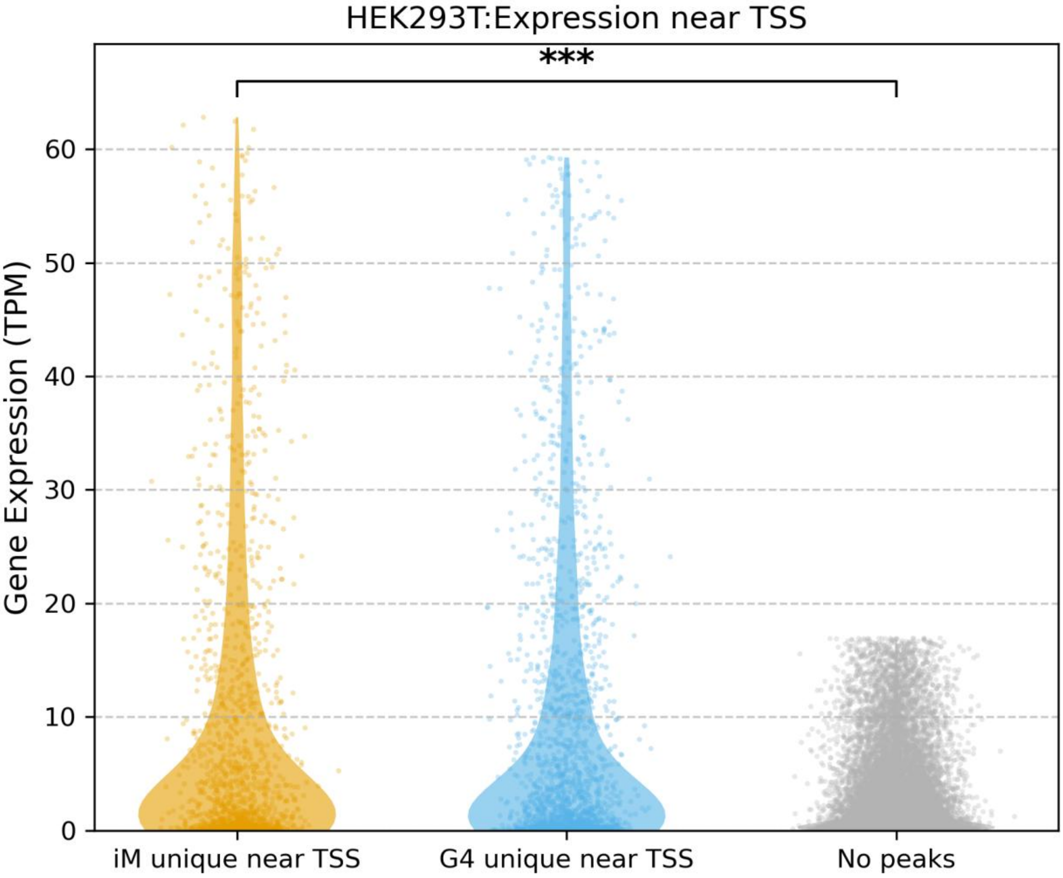


**Figure S25.** iM-only peaks near TSS are associated with elevated gene expression. Violin plots showing TPM distributions for genes with iM-only, G4-only, and no peaks within ±1 kb of TSS in HEK293T cells. iM-only genes show significantly higher expression than background ($P = 2.2 \times 10^{-114}$, Wilcoxon test).
