## Supplemental Tables for "Double-edged DNA structure code in genome evolution"

**Table S1. T2T genomic data for great apes**

| Species | GenBank accession | Chromosomes | Genome length (Mb) |
| --- | --- | --- | --- |
| Human | GCA_009914755.4 | 1–22, X, Y | 3117.28 |
| Chimpanzee | GCA_028858775.2 | 1–23, X, Y | 3177.74 |
| Bonobo | GCA_029289425.2 | 1–23, X, Y | 3244.51 |
| Gorilla | GCA_029281585.2 | 1–23, X, Y | 3545.83 |
| B. orangutan | GCA_028885625.2 | 1–23, X, Y | 3220.94 |
| S. orangutan | GCA_028885655.2 | 1–23, X, Y | 3259.08 |

**Table S2. Numbers of downloaded prokaryotic and eukaryotic genomes**

| RefSeq | n | GC content | iM count range | % without iMs | Avg. iM density (iMs/Mb) |
| --- | --- | --- | --- | --- | --- |
| Archaea | 619 | 0.508±0.125 | 0–2,063 | 0.65% | 50.61±48.22 |
| Bacteria | 47,373 | 0.497±0.124 | 0–14,784 | 4.17% | 47.94±93.35 |
| Fungi | 128 | 0.460±0.065 | 45–35,452 | 0.00% | 72.72±67.96 |
| Invertebrates | 223 | 0.376±0.048 | 46–3,089,389 | 0.00% | 54.31±64.16 |
| Plants | 131 | 0.385±0.059 | 391–3,286,190 | 0.00% | 58.39±78.63 |
| Protozoa | 43 | 0.377±0.139 | 0–19,132 | 4.65% | 66.58±86.02 |
| Mammals | 126 | 0.416±0.013 | 543,144–1,945,551 | 0.00% | 194.00±60.22 |
| Other vertebrates | 284 | 0.421±0.021 | 43,531–3,790,795 | 0.00% | 154.78±104.23 |

**Table S3. Representative iM-forming sequences selected for validation by UV melting: 2.5 μM DNA in 10 mM NaCaco buffer with 100 mM KCl at pH 5.5. *$T_m$ given as average for the whole melt**

| Name | Sequence | $T_m$ at 295 nm /°C | $T_m$ at 260 nm /°C |
|---|---|---|---|
| C1-seq1 | CCCCGCCCAGTGACACCCGGGGCAACCC | 44.7 ± 0.9 | 51.0 ± 1.0 |
| C1-seq2 | CCCGGCGCCCCACTCAGGGCCCTGCCCC | 37.8 ± 0.8 | 43.0 ± 1.0 |
| C1-seq3 | CCCGGGAACCCGAGCTCAGGCCCCGCCC | 42.5 ± 0.9 | 47.3 ± 0.2 |
| C1-seq4 | CCCGCCCGGCGCCCCGCGGAGAACGCCC | 33.4 ± 0.6 | 42.4 ± 0.2 |
| C1-seq5 | CCCCGGCCCCAGTCCGGTCCGCCCGCCC | 43.3 ± 0.9 | 47.1 ± 0.7 |
| C2-seq1 | CCCACCCCCCACCCCCCACTCACCACCC | 52.6 ± 0.3 | 52.6 ± 0.6 |
| C2-seq2 | CCCATAACCCCCTCCCTGACCTTGACCC | 43.0 ± 0.1 | 43.5 ± 0.3 |
| C2-seq3 | CCCGCCCCCTGTCTCACAGGCCCCGCCC | 50.6 ± 0.5 | 51.6 ± 0.2 |
| C2-seq4 | CCCCCATATCCCCGCTACCCTCCTCCCC | 55.7 ± 0.3 | 55.8 ± 0.2 |
| C2-seq5 | CCCGTCCCCGCCCCGTCGCCGAGTCCCC | 52.2 ± 0.4 | 51.2 ± 0.3 |
| C3-seq1 | CCCCGCACTCCCCCCCCACCCCCGCCCC | 61.4 ± 0.3 | 61.4 ± 0.1 |
| C3-seq2 | CCCCCTGTCTCCCCCTCCCCCTCTCCCC | 61.5 ± 0.2 | 61.6 ± 0.2 |
| C3-seq3 | CCCTCCCCCCCCACCCCCCCGCCCCCCC | 63.9 ± 0.5 | 63.9 ± 0.5 |
| C3-seq4 | CCCCCTTTCCCCCTTCCCCCCTTCCCCC | 66.8 ± 0.6 | 67.2 ± 0.6 |
| C3-seq5 | CCCCCGCTCCCCCTCTCCCCCTCTCCCC | 63.9 ± 0.1 | 64.1 ± 0.1 |

**Table S4. Representative iM-forming sequences selected for validation by circular dichroism**

| Name | Group | Gene | Chrom | Start | End | Strand | Length | C-tract | Score | Sequence |
|---|---|---|---|---|---|---|---|---|---|---|
| CD1 | All-ape | | chr12 | 76516994 | 76517014 | - | 21 | 3 | 0.747 | CCCCCCCCCCCTCCCCCTCCC |
| CD2 | All-ape | | chr11 | 75541814 | 75541839 | - | 26 | 3 | 0.715 | CCCTGTCCCTAGTCTCCCGTTCTCCC |
| CD3 | Homininae | | chr5 | 138728142 | 138728163 | - | 22 | 3 | 0.780 | CCCTTGTCCCATCCCGGTTCCC |
| CD4 | Homininae | | chr3 | 198729721 | 198729745 | + | 25 | 3 | 0.730 | CCCACGTCTTCCCAGCCCTTGGCCC |
| CD5 | Hominini | | chr10 | 104708126 | 104708153 | - | 28 | 3 | 0.741 | CCCCAGTCCCGGCCCCTCTTTGTGTCCC |
| CD6 | Hominini | | chr16 | 23359682 | 23359702 | - | 21 | 3 | 0.720 | CCCCCCCTCCCCCCCTTCCCC |
| CD7 | HumanSpecific | | chr13 | 24020507 | 24020527 | + | 21 | 4 | 0.744 | CCCCTCCCCGCCCCCCCCCCC |
| CD8 | HumanSpecific | | chr1 | 233788015 | 233788041 | - | 27 | 5 | 0.721 | CCCCCTTCCCCCTCCTCCCCCTCCCCC |
| CD9 | T2D | STAT3 | chr17 | 43244975 | 43245002 | - | 28 | 3 | 0.684 | CCCGTGTCTTCGGGCCCCCCTCCCTCCC |
| CD10 | T2D | PRKAG1 | chr12 | 48981534 | 48981556 | - | 23 | 4 | 0.674 | CCCCCGCCCCCCACCCCACCCCC |
